# Opponent prefrontal neuromodulatory systems enable flexible social choice

**DOI:** 10.64898/2026.12.15.774307

**Authors:** Dahee Jung, Grace M. Parmer, Elodie Kim, Ana P. F. Waltrick, Felix H. Taschbach, Francesca S. Massa, Claire E. Cho, Wanyi Guo, Aida Mohammadkhani, Hao Li, Reesha R. Patel

**Affiliations:** Stephen M. Stahl Center for Psychiatric Neuroscience, Department of Psychiatry and Behavioral Sciences, Northwestern University Feinberg School of Medicine, Chicago, IL, USA; Allen Institute, Seattle, WA, USA

## Abstract

Whether an unfamiliar individual represents an opportunity or a risk depends on the environmental context. Social animals must therefore adjust their preferences for novel and familiar individuals as circumstances change. Yet how the brain adapts social choice to changing conditions remains poorly understood. Here we identify opposing corticotropin-releasing factor (CRF) and oxytocin (OXT) neuromodulatory systems in the prelimbic medial prefrontal cortex that bias social preference toward novelty and familiarity, respectively, in mice. CRF receptor 1 (CRFR1)-expressing neurons bidirectionally regulate social preference independently of recognition memory, while the geometry of their population activity closely tracks individual preferences. OXT receptor (OXTR) activation reduces the excitability of novelty-promoting CRFR1 neurons, providing a cellular basis for the opposing effects of these systems on social choice. To investigate how these systems support behavioral flexibility, we establish a paradigm in which environmental threat reverses social preference from novelty toward familiarity within the same animals. This reversal is accompanied by changes in OXT signaling and a reorganization of CRFR1 population representations that preserves information distinguishing novel and familiar individuals. Under safe conditions, CRFR1 signaling supports novelty preference, whereas OXTR signaling maintains familiarity preference under threat, suggesting that environmental context shifts the balance between these neuromodulatory systems. Activating CRFR1 neurons or inhibiting either OXTR neurons or OXTR signaling redirects social preference toward novelty despite the threatening context. Our findings reveal a prefrontal circuit mechanism through which opposing neuromodulatory systems enable social preferences to adapt to changing environmental conditions.

---

Social decisions are inherently context-dependent. An individual preferred under one set of circumstances may be less desirable under another. For social animals, choosing between unfamiliar and familiar individuals involves balancing the opportunities of new social encounters with the benefits of established relationships. Rodents naturally investigate unfamiliar individuals more than familiar ones^1,2^, a tendency that has provided a foundation for identifying neural circuits underlying social recognition and novelty preference^3–6^. However, how the brain adjusts these social preferences when environmental conditions change remains poorly understood.

The medial prefrontal cortex (mPFC) plays a central role in flexible decision-making by integrating information about available options with internal state and environmental context. Studies have identified distinct prefrontal neuronal populations that exert opposing influences on behavior, providing a mechanism for selecting between competing responses^7–12^. The contribution of these populations to behavioral choice can be shaped by neuromodulatory signals, including neuropeptides, which regulate prefrontal circuit function and influence social and motivated behaviors according to internal state and experience^5,13–17^. Neuropeptidergic signaling may therefore shape prefrontal computations by regulating the relative influence of competing neuronal populations, allowing behavioral preferences to adapt to changing environmental conditions.

Here, we identify opposing corticotropin-releasing factor (CRF) and oxytocin (OXT) systems in the prelimbic medial prefrontal cortex (PL) that bias social preference toward novelty and familiarity, respectively. We show that PL CRF receptor 1 (CRFR1) signaling and CRFR1-expressing neurons regulate social preference independently of recognition memory, and that the organization of PL CRFR1 population activity predicts individual differences in social preference. We further demonstrate that environmental threat reverses social preference from novelty toward familiarity within the same animals, accompanied by changes in PL OXT signaling and a reorganization of PL CRFR1 population activity patterns. Inhibiting PL CRFR1 signaling shifts preference toward familiarity under safe conditions, whereas inhibiting PL OXT receptor (OXTR) signaling restores novelty preference under threat. Similarly, activating PL CRFR1-expressing neurons or inhibiting PL OXTR-expressing neurons restores novelty preference under threat, demonstrating opposing influences of these prefrontal populations on social choice.

## PL CRFR1 neurons bias social choice toward novelty

Previous studies have implicated mPFC circuits involving CRF and CRFR1-expressing neurons in social novelty preference.

CRF projections from the infralimbic cortex to the lateral septum suppress interactions with familiar individuals^5^, while our previous work showed that ablation of PL CRFR1 neurons abolishes social novelty preference^18^. However, whether these PL CRFR1 neurons actively bias social choice between familiar and unfamiliar individuals remains unclear.

To investigate this, we used CRFR1-Cre mice and chemogenetics to bidirectionally manipulate PL CRFR1 neurons during a three-chamber social preference test (**Fig. 1a,b**). In females, activation of PL CRFR1 neurons did not alter sociability but enhanced social novelty preference relative to controls (**Fig. 1c,d**). Conversely, inhibition of PL CRFR1 neurons did not alter sociability but reversed social preference toward familiarity (**Fig. 1e,f**). This bidirectional regulation of social preference suggested that PL CRFR1 neurons influence the relative motivational value of social partners rather than social recognition. Consistent with this, inhibition of PL CRFR1 neurons did not impair social recognition in a five-trial habituation-dishabituation task (**Fig. 1g**). Manipulating PL CRFR1 neurons also did not alter novel object preference (**Extended Data Fig. 1a-c**), suggesting that these neurons do not generally regulate preference for novelty. Interestingly, inhibition of PL CRFR1 neurons did not alter sociability, social novelty preference, social recognition, or novel object preference in males (**Extended Data Fig. 1d-g**).

**Fig. 1:**
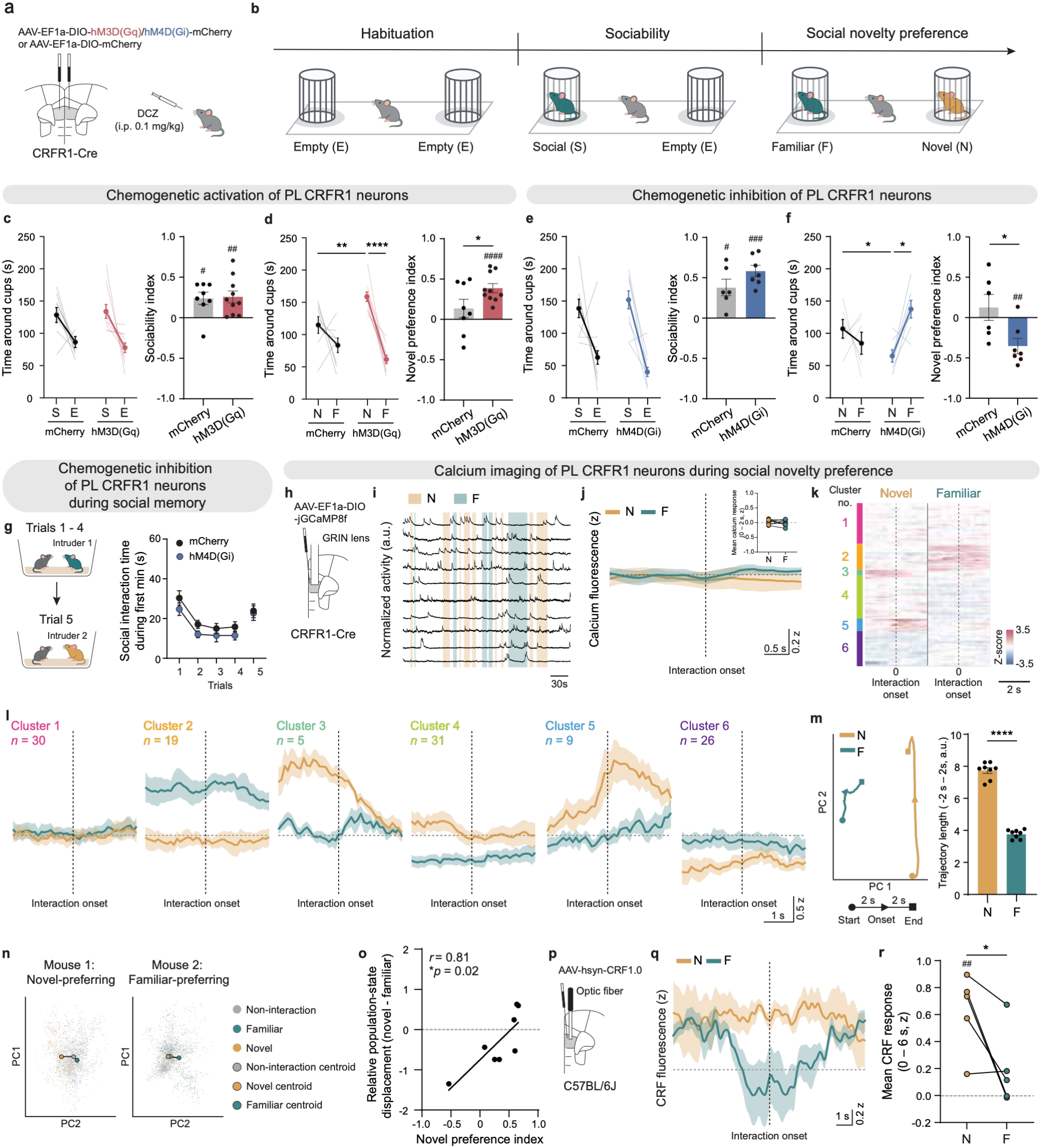
PL CRF-CRFR1 system promotes social novelty preference. **a**, Viral strategy for chemogenetic activation and inhibition of PL CRFR1 neurons in CRFR1-Cre mice. **b**, Schematic of the three-chamber social preference test consisting of habituation, sociability and social novelty preference phases. **c**, Chemogenetic activation of PL CRFR1 neurons did not affect sociability (*N* = 8 mCherry and 10 hM3D(Gq) female mice; two-way RM ANOVA, main effect of social: *F*(1, 16) = 20.68, \*\*\**P* < 0.001). **d**, Chemogenetic activation of PL CRFR1 neurons increased social novelty preference (*N* = 8 mCherry and 10 hM3D(Gq) female mice; two-way RM ANOVA, interaction: *F* (1, 16) = 7.800, \**P* = 0.0130 with Šídák’s multiple-comparisons test; two-sided unpaired *t*-test, \**P* = 0.0498). **e**, Chemogenetic inhibition of PL CRFR1 neurons did not affect sociability (*N* = 6 mCherry and 7 hM4D(Gi) female mice; two-way RM ANOVA, main effect of social: *F*(1, 11) = 57.80, \*\*\*\**P*<0.0001). **f**, Chemogenetic inhibition of PL CRFR1 neurons shifted social preference toward familiar mice (*N* = 6 mCherry and 7 hM4D(Gi) female mice, two-way RM ANOVA, interaction: *F* (1, 11) = 7.222, \**P* = 0.0211 with Šídák’s multiple-comparisons test; two-sided unpaired *t*-test, \**P* = 0.0229). **g**, Schematic of the five-trial social memory test (left). Chemogenetic inhibition of PL CRFR1 neurons did not affect social memory (right; *N* = 6 mCherry and 7 hM4D(Gi) female mice; two-way RM ANOVA, main effect of trials: *F*(4, 44) = 10.99, \*\*\*\**P*<0.0001). **h**, Viral strategy and GRIN lens implantation for monitoring PL CRFR1 neuronal activity during the three-chamber social preference test. **i**, Representative calcium traces from individual PL CRFR1 neurons during the social novelty preference test. Shaded areas indicate novel and familiar social interactions. **j**, PL CRFR1 neuronal activity aligned to the onset of novel and familiar social interactions. Mean calcium responses did not differ between novel and familiar social interactions (inset; *n* = 120 neurons/*N* = 8 female mice). **k**, Heatmap of individual PL CRFR1 neuronal responses during the novel and familiar interactions, grouped into six functional activity clusters (*n* = 120 neurons/*N* = 8 female mice). **l**, Mean activity traces of PL CRFR1 neurons within each functional cluster. **m**, PL CRFR1 population trajectories during novel and familiar interactions separated along PC1 (left), with greater trajectory lengths during novel than familiar interactions (right; *n* = 120 neurons/*N* = 8 female mice; two-sided paired *t*-test, \*\*\*\**P* < 0.0001). **n**, Representative distributions of PL CRFR1 population activity in PCA space during non-interaction periods and interactions with novel and familiar mice, shown for a novel-preferring (left) and a familiar-preferring (right) mouse. Centroids indicate the mean population state for each condition. **o**, Relative population-state displacement positively correlated with social novelty preference index (*N* = 8 female mice, two-sided Pearson correlation, *r* = 0.8076, \**P* = 0.0153). **p**, Viral strategy and optic fiber implantation for monitoring CRF release in the PL during the three-chamber social preference test. **q, r**, PL CRF release was elevated during novel social interactions and reduced during familiar social interactions relative to novel interactions (*N* = 5 female mice; two-sided paired *t*-test, \**P* = 0.0495). Error bars indicate ±s.e.m. E, empty; S, social; N, novel; F, familiar; PL, prelimbic cortex; DCZ, deschloroclozapine; PC, principal component. \**P* < 0.05, \*\**P* < 0.01 and \*\*\*\**P* < 0.0001. ^#^*P* < 0.05, ^##^*P* < 0.01, ^###^*P* < 0.001 and ^####^*P* < 0.0001 (two-sided one-sample *t*-tests against zero). Full statistical results are provided in **Supplementary Table 1**. See also associated **Extended Data Figs. 1-3**.

The ability of PL CRFR1 neurons to bidirectionally bias social choice raised the question of how these neurons represent the available social options. Using miniature microscopy, we monitored calcium activity in individual PL CRFR1 neurons during social choice in female mice (**Fig. 1h,i**). Although mean population responses did not differ significantly between novel and familiar interactions (**Fig. 1j**), individual PL CRFR1 neurons exhibited heterogeneous responses to the two social partners. Unsupervised clustering revealed six neuronal subpopulations characterized by distinct patterns of excitation and inhibition during novel and familiar interactions (**Fig. 1k,l**). The diversity of individual neuronal responses, despite comparable mean population activity, prompted us to examine whether social partners could instead be distinguished by patterns of activity across the neuronal population. Indeed, principal component analysis revealed distinct population trajectories associated with novel and familiar interactions, with separation along the first principal component evident even before interaction onset (**Fig. 1m**). Social familiarity therefore emerged as a prominent organizing feature of PL CRFR1 population activity.

Although these findings demonstrate that PL CRFR1 population activity distinguishes between novel and familiar individuals, they do not establish how these representations relate to social preference. We hypothesized that the organization of behaviorally-relevant population states might reflect individual social preferences. We therefore quantified the displacement of novel and familiar interaction-associated population states from the non-interaction state. In a novelty-preferring mouse, the novel interaction state was displaced farther from the non-interaction state than the familiar interaction state, whereas the opposite pattern was observed in a familiarity-preferring mouse (**Fig. 1n**). Across mice, the relative population-state displacement correlated with social novelty preference (**Fig. 1o**), indicating that the organization of social representations within the PL CRFR1 population reflected individual social preferences.

PL CRFR1 population responses did not distinguish between investigation of a social stimulus and an empty cup in females or males (**Extended Data Fig. 2a-c**). Although novel social interactions also elicited longer population trajectories in males, the relationship between population-state geometry and social preference was not detected in males (**Extended Data Fig. 2d-g**). Moreover, population responses did not distinguish between novel and familiar objects in either sex (**Extended Data Fig. 2h-j**).

We next asked how endogenous CRF signaling is engaged during social choice. Using a genetically encoded fluorescent CRF sensor, we monitored CRF dynamics in the PL during the three-chamber social preference test (**Fig. 1p**). CRF signaling during novel interactions was significantly elevated relative to the session mean, with this elevation apparent even before interaction onset. In contrast, engagement with familiar individuals was accompanied by a transient decrease in CRF signaling, resulting in significantly lower CRF responses during familiar than novel interactions (**Fig. 1q,r**). Ongoing CRF signaling may establish a neuromodulatory state that favors novelty, whereas engagement with familiar individuals involves a transient disengagement of this signal.

CRF responses did not distinguish between investigation of a social stimulus and an empty cup (**Extended Data Fig. 3a-c**), and differential CRF signaling during novel and familiar social interactions was not detected in males (**Extended Data Fig. 3d,e**). Moreover, CRF responses did not distinguish between novel and familiar objects in either sex (**Extended Data Fig. 3f-h**). Together, these findings identify a prominent role for the PL CRF-CRFR1 system in female social choice, consistent with previous reports of sex-specific behavioral functions of prefrontal CRF circuits^15,19^. We therefore focused subsequent experiments on female mice.

### An opposing OXT system biases social choice toward familiarity

The finding that PL CRFR1 neurons promote social novelty preference raised the question of how their influence might be counterbalanced when mice favor familiar individuals. OXTR-expressing neurons emerged as a candidate opposing population, given their established role in regulating female social behavior through prefrontal inhibitory circuits^14^. OXTRs are enriched in inhibitory neurons within superficial cortical layers^14,17,20^, whereas CRFR1 is predominantly expressed in excitatory pyramidal neurons within the same layers^15,18^. OXT increases the excitability of OXTR-expressing interneurons^14^, which can inhibit neighboring pyramidal neurons^15,20^, suggesting that local inhibition may allow OXT signaling to counterbalance the novelty-promoting CRF-CRFR1 system.

To test this possibility, we performed whole-cell current-clamp recordings from PL CRFR1 neurons in acute brain slices. Bath application of an OXTR agonist reduced current-evoked firing in PL CRFR1 neurons (**Fig. 2a, Extended Data Table 1**), providing a physiological basis for the opposing behavioral functions of these two systems.

**Fig. 2:**
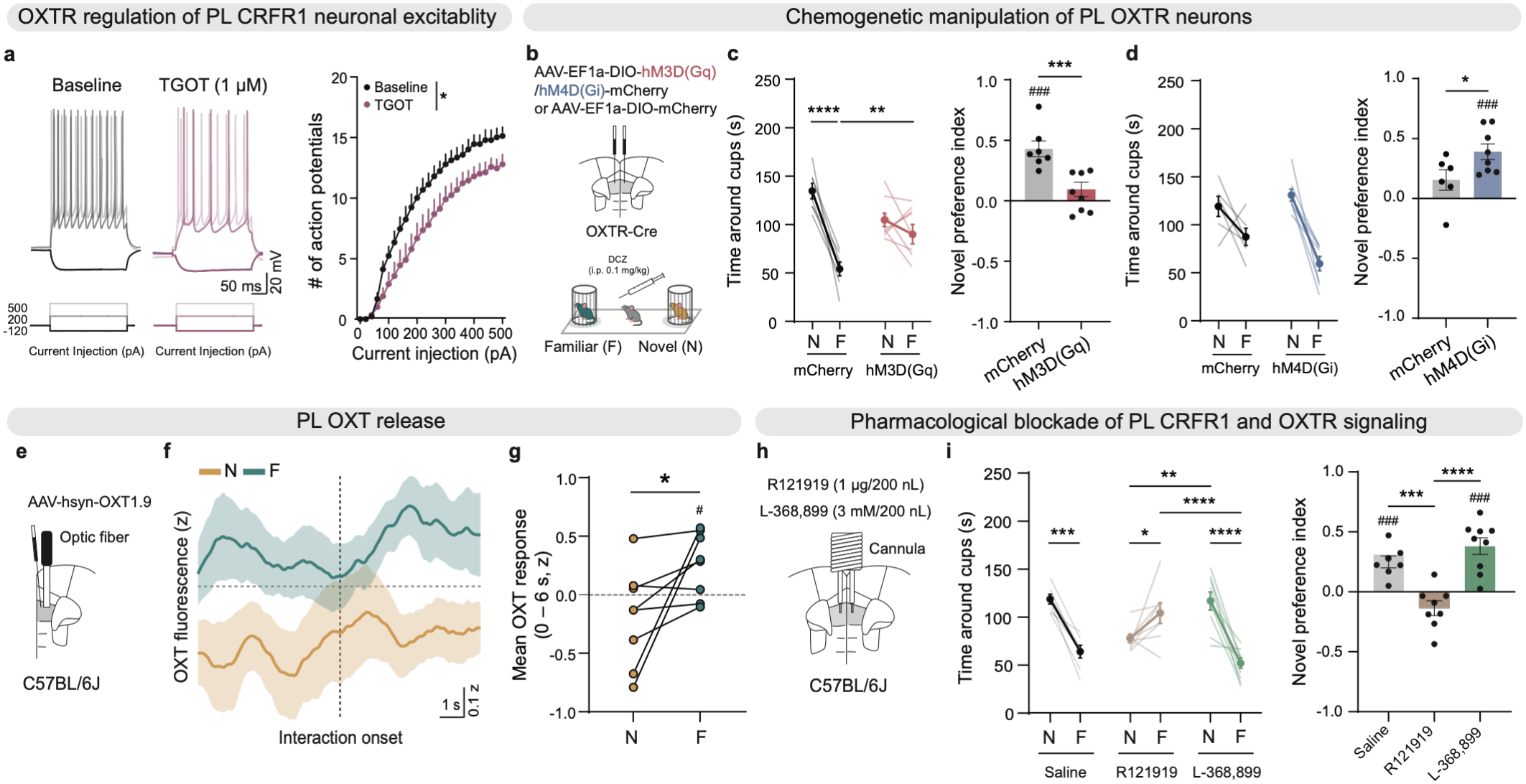
PL OXT-OXTR system favors social familiarity. **a**, Pharmacological activation of OXTR signaling with TGOT (1 μM) reduced the excitability of layer 2/3 CRFR1 neurons in the PL. Representative action potential traces (left) and the number of evoked action potentials as a function of injected current (right) at baseline and following TGOT application (*n* = 9 neurons/*N* = 4 female mice; two-way RM ANOVA, interaction: *F*(1.672, 13.38) = 4.678, \**P* = 0.0338 with Šídák’s multiple-comparisons test). **b**, Viral strategy for chemogenetic activation and inhibition of PL OXTR neurons in OXTR-Cre mice during the three-chamber social preference test. **c**, Chemogenetic activation of PL OXTR neurons reduced social novelty preference (*N* = 7 mCherry and 8 hM3D(Gq) female mice; two-way RM ANOVA, interaction: *F*(1, 13) = 17.54, \*\**P* = 0.0011 with Šídák’s multiple-comparisons test; two-sided unpaired *t*-test, \*\*\**P* = 0.0009). **d**, Chemogenetic inhibition of PL OXTR neurons increased social novelty preference (*N* = 6 mCherry and 8 hM4D(Gi) female mice; two-way RM ANOVA, main effect of social: *F*(1, 12) = 28.16, \*\*\**P* = 0.0002; two-sided unpaired *t*-test, \**P* = 0.0452). **e**, Viral strategy and optic fiber implantation for monitoring OXT release in the PL during the three-chamber social preference test. **f, g**, PL OXT release was elevated during familiar social interactions and was greater during familiar than novel social interactions (*N* = 8 female mice; two-sided paired *t*-test, \**P* = 0.0476). **h**, Schematic of pharmacological blockade of PL CRFR1 and OXTR signaling in C57BL/6J mice during the three-chamber social preference test. **i**, Pharmacological blockade of PL CRFR1, but not OXTR, reduced social novelty preference (*N* = 7 saline, 8 R121919 and 9 L-368,899 female mice; two-way RM ANOVA, interaction: *F*(2, 21) = 21.14, \*\*\*\**P* < 0.0001 with Šídák’s multiple-comparisons test; one-way ANOVA, *F*(2, 21) = 20.01, \*\*\*\**P* < 0.0001 with Tukey’s multiple-comparisons test). Error bars indicate ±s.e.m. PL, prelimbic cortex; DCZ, deschloroclozapine. N, novel; F, familiar. \**P* < 0.05, \*\**P* < 0.01, \*\*\**P* < 0.001 and \*\*\*\**P* < 0.0001. ^#^*P* < 0.05 and ^###^*P* < 0.001 (two-sided one-sample *t*-tests against zero). Full statistical results are provided in **Supplementary Table 1**. See also associated **Extended Data Figs. 4 and 5; Extended Data Table 1**.

We next asked whether PL OXTR neurons exert an opposing influence on social choice. Using OXTR-Cre mice and chemogenetics, we bidirectionally manipulated PL OXTR neurons during the three-chamber social preference test (**Fig. 2b**). In contrast to PL CRFR1 neurons, activation of PL OXTR neurons reduced social novelty preference, whereas inhibition of these neurons enhanced novelty preference relative to their respective controls (**Fig. 2c,d**).

To determine whether these effects on social preference were independent of recently acquired social memories, we repeated these experiments using a familiar cagemate as the familiar social stimulus and observed similar effects on social preference (**Extended Data Fig. 4a-c**). Neither manipulation significantly altered sociability or novel object preference (**Extended Data Fig. 4d-i**). Together, these findings support a role for PL OXTR neurons in biasing social choice toward familiarity.

We then examined whether endogenous OXT signaling differentiates novel and familiar social partners. Using a genetically encoded fluorescent OXT sensor (**Fig. 2e**), we found that OXT responses were greater during familiar than novel interactions (**Fig. 2f,g**). OXT responses did not distinguish between investigation of a social stimulus and an empty cup or between novel and familiar objects (**Extended Data Fig. 5a-d**). These opposing patterns of CRF and OXT signaling suggest that their relative engagement may bias social choice toward novelty or familiarity.

To determine whether endogenous signaling through cognate neuropeptide receptors contributes to social preference, we pharmacologically inhibited CRFR1 or OXTR signaling in the PL (**Fig. 2h**). Inhibiting CRFR1 signaling reduced social novelty preference relative to saline-treated controls, whereas inhibiting OXTR signaling did not significantly alter social preference relative to controls (**Fig. 2i**). Neither manipulation significantly altered sociability (**Extended Data Fig. 5e,f**). Endogenous CRFR1 signaling therefore appears particularly important for supporting the naturally expressed preference for social novelty.

### Threat reverses social preference from novelty to familiarity

Having identified opposing CRF and OXT systems that bias social preference, we next investigated how environmental context influences social choice. We focused on threat, reasoning that familiar social partners might become more desirable in threatening environments. To test this, we developed a threat-associated social choice task in which mice first chose between a familiar cagemate and an unfamiliar individual in a safe environment. The following day, the environment was paired with footshocks in the absence of social partners, after which mice were returned to the threat-associated environment and given the same social choice (**Fig. 3a**).

**Fig. 3:**
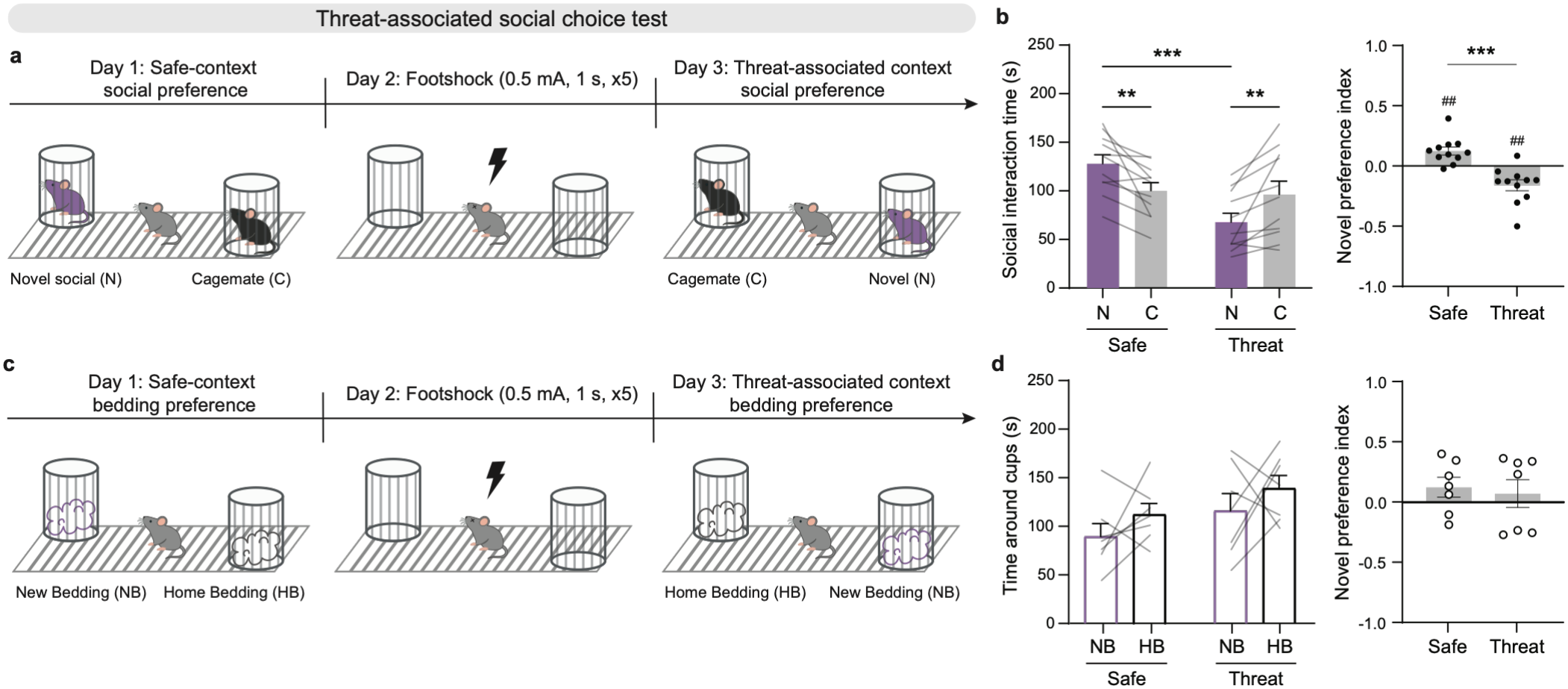
Threat-associated context reverses social novelty preference. **a**, Schematic of the threat-associated social choice test in which mice were tested for social preference in a safe context (Day 1), exposed to footshocks (Day 2) and retested for social preference in a threat-associated context (Day 3). **b**, Mice preferred novel individuals in the safe context but shifted their preference toward cagemates in the threat-associated context (*N* = 11 female mice; two-way RM ANOVA, interaction: *F*(1, 20) = 22.86, \*\*\**P* = 0.0001 with Šídák’s multiple-comparisons test; two-sided paired *t*-test, \*\*\**P* = 0.0002). **c**, Schematic of the threat-associated bedding preference test in which mice were exposed to new and home-cage bedding before and after footshock exposure. **d**, Threat-associated context did not significantly alter bedding preference (*N* = 7 female mice). Error bars indicate ±s.e.m. PL, prelimbic cortex; N, novel social; C, cagemate; NB, new bedding; HB, home-cage bedding. \*\**P* < 0.01 and \*\*\**P* < 0.001. ^##^ *P* < 0.01 (two-sided one-sample *t*-test againt zero). Full statistical results are provided in **Supplementary Table 1**. See also associated **Extended Data Fig. 6**.

Under safe conditions, mice preferred the unfamiliar individual. Following threat conditioning, however, this preference reversed, with the same mice now favoring their familiar cagemate (**Fig. 3b**). To determine whether threat promotes familiarity preference beyond social partner choice, we tested preference for home-cage versus new bedding (**Fig. 3c**). Threat conditioning did not alter bedding preference (**Fig. 3d**). The distribution of footshocks across the two sides of the testing environment did not differ significantly (**Extended Data Fig. 6a,b**). Furthermore, mice recovered social novelty preference when subsequently tested in a new, safe environment (**Extended Data Fig. 6c,d**). This reversible shift allowed us to investigate how opposing prefrontal neuromodulatory systems contribute to behavioral flexibility.

### Threat alters OXT signaling and CRFR1 neuronal recruitment

We asked whether the bias toward familiarity following threat conditioning was accompanied by differential engagement of OXT signaling during social interactions. We monitored OXT dynamics in the PL during social choice before and after threat conditioning (**Fig. 4a,b**). Under both conditions, OXT signaling during novel interactions was significantly reduced relative to the session mean. However, OXT signaling was significantly greater during familiar than novel interactions only in the threat-associated environment, where mice preferentially engaged with familiar individuals (**Fig. 4c,d**).

**Fig. 4:**
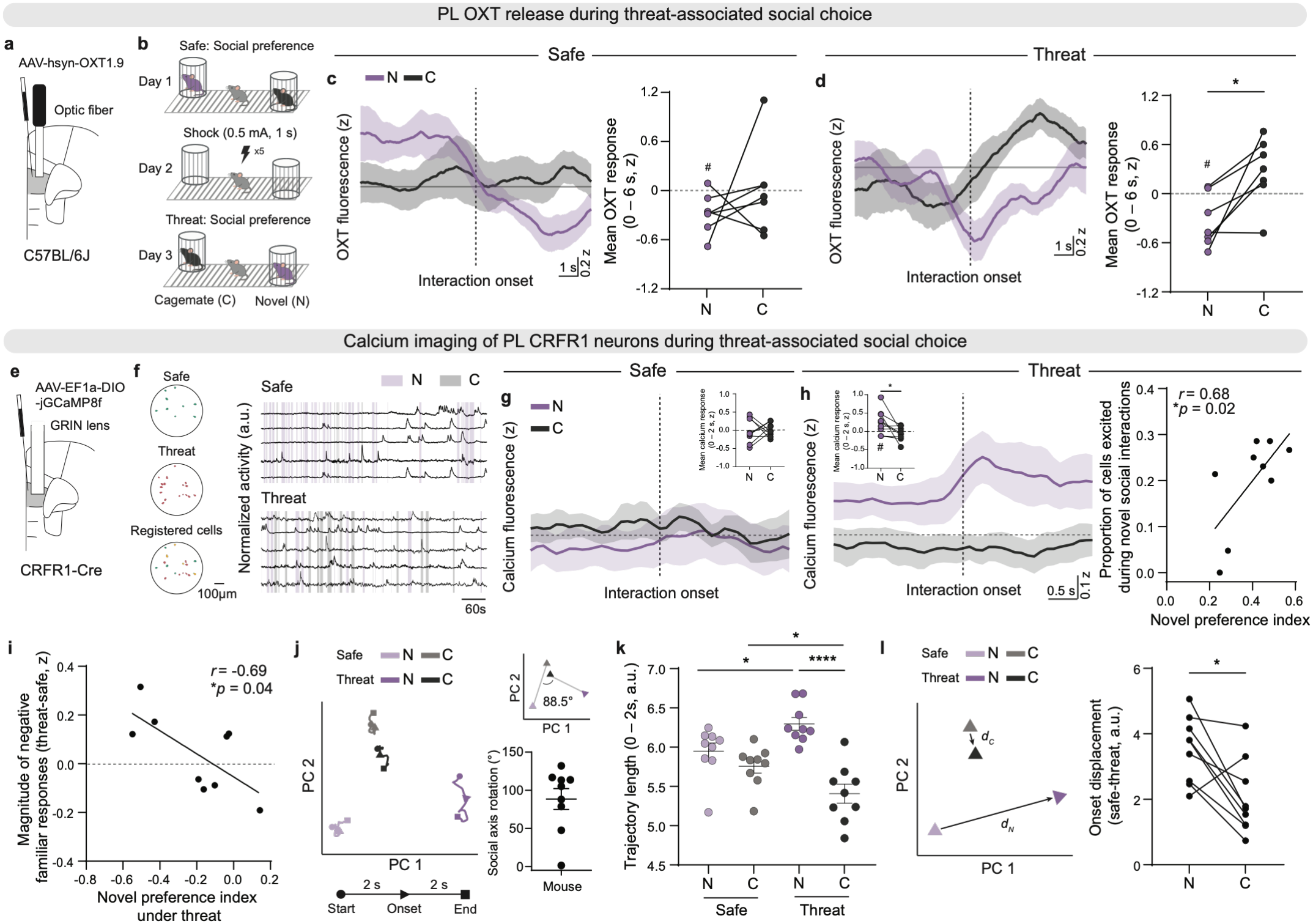
Threat-associated context reshapes PL OXT release and CRFR1 population dynamics during social choice. **a**, Viral strategy and optic fiber implantation for monitoring OXT release in the PL. **b**, Schematic of the threat-associated social choice test. **c**, In the safe context, PL OXT signaling decreased during novel social interactions. Mean OXT responses did not differ significantly between novel and cagemate interactions in the safe context (*N* = 7 female mice). **d**, In the threat-associated context, PL OXT signaling decreased during novel social interactions and was significantly higher during interactions with familiar cagemates (*N* = 7 female mice; two-sided paired *t*-test, \**P* = 0.0136). **e**, Viral strategy and GRIN lens implantation for monitoring PL CRFR1 neuronal activity during the threat-associated social choice test. **f**, Representative cell contour maps of PL CRFR1 neurons registered across safe and threat-associated contexts (left) and individual calcium traces from co-registered neurons during social interactions (right). **g**, PL CRFR1 neuronal activity did not differ between novel and cagemate interactions in the safe context (inset; *n* = 116 neurons/*N* = 9 female mice). **h**, PL CRFR1 neuronal activity increased during novel interactions and was greater than cagemate interactions in the threat-associated context (left; *n* = 116 neurons/*N* = 9 female mice; two-sided paired *t*-test, \**P* = 0.0300). The proportion of neurons excited to novel interaction positively correlated with the social novel preference index (right; *n* = 116 neurons/*N* = 9 female mice; two-sided Pearson correlation, *r* = 0.6816, \**P* = 0.0216). **i**, Greater increases in inhibitory responses to cagemates were associated with stronger social familiarity preference under threat (*n* = 116 neurons/*N* = 9 female mice, two-sided Pearson correlation, *r* = - 0.6896, \**P* = 0.0398). **j**, PL CRFR1 population activity trajectories during novel and familiar social interactions under safe and threat conditions (left). The axis separating novel and familiar social representations rotated by approximately 90° between contexts (right). **k**, Under threat, PL CRFR1 population trajectory lengths increased during novel social interactions and decreased during cagemate interactions (*n* = 116 neurons/*N* = 9 female mice; two-way RM ANOVA, interaction: *F*(1, 16) = 21.39, \*\*\**P* = 0.0003 with Šídák’s multiple-comparisons test). **l**, Schematic of population-state displacement at interaction onset between safe and threat-associated contexts (left). Relative population-state displacement across contexts was greater for novel than for cagemate interactions (right; *n* = 116 neurons/*N* = 9 female mice; two-sided paired *t*-test, \**P =* 0.0114). Error bars indicate ±s.e.m. PL, prelimbic cortex; N, novel social; C, cagemate; D1, Day 1; D3, Day 3; PC, principal component; *d*_*C*_, distance between cagemate population states across contexts; *d*_*N*_, distance between novel population states across contexts. \**P* < 0.05 and \*\*\**P* < 0.001. ^#^*P* < 0.05 (two-sided one-sample *t*-tests against zero). Full statistical results are provided in **Supplementary Table 1**. See also associated **Extended Data Fig. 7**.

Given that OXTR activation reduces the excitability of PL CRFR1 neurons (**Fig. 2a**), we hypothesized that OXT signaling may constrain the recruitment of these novelty-promoting neurons. Under threat, greater OXT signaling during familiar than novel interactions might therefore preferentially constrain CRFR1 neuronal activity during familiar encounters. To investigate this, we used longitudinal calcium imaging to track the same PL CRFR1 neurons during social choice before and after threat conditioning (**Fig. 4e,f**). Under safe conditions, consistent with our observations in the three-chamber test (**Fig. 1j**), mean PL CRFR1 population responses did not differ significantly between novel and familiar interactions (**Fig. 4g**). Under threat, although mice preferentially interacted with familiar individuals, PL CRFR1 population responses were greater during encounters with novel individuals. Importantly, the extent to which this novelty-promoting population was recruited during novel interactions was positively associated with individual social novelty preference (**Fig. 4h**).

Conversely, we reasoned that greater suppression of PL CRFR1 neurons during familiar interactions might favor familiarity preference. Indeed, the increase in the magnitude of negative neuronal responses during familiar interactions following threat conditioning correlated with greater familiarity preference (**Fig. 4i**). Thus, individual social preferences under threat were associated with both the recruitment of PL CRFR1 neurons during novel interactions and their suppression during familiar interactions.

Having established that the geometry of PL CRFR1 population activity reflects individual social preference (**Fig. 1o**), we next asked how these representations change when preference shifts within the same animal. As in the three-chamber task (**Fig. 1m**), population trajectories associated with novel and familiar interactions were distinct under safe conditions. This separation was preserved following threat conditioning but emerged along a different, nearly orthogonal axis of population activity (**Fig. 4j**). Consistent with this reorganization, classifiers could distinguish novel from familiar interactions within each environmental condition, but decoding performance fell to chance levels when classifiers were trained and tested across conditions (**Extended Data Fig. 7**). Thus, threat reorganizes how social information is represented within the PL CRFR1 population without eliminating information distinguishing the available social partners.

This reorganization was asymmetric. Following threat conditioning, population trajectories associated with familiar interactions became shorter (**Fig. 4k**), and population states associated with familiar interactions underwent less displacement across contexts than those associated with novel interactions (**Fig. 4l**). The more restricted population dynamics associated with familiar interactions are consistent with the possibility that increased inhibitory control over PL CRFR1 neurons favors familiarity-directed behavior under threat.

### Rebalancing opposing PL CRFR1 and OXTR systems restores social novelty preference under threat

If the threat-induced shift in social preference reflects a change in the balance between opposing prefrontal neuromodulatory influences, then either increasing the activity of PL CRFR1 neurons or reducing the activity of PL OXTR neurons should redirect social choice toward novelty.

Consistent with this prediction, chemogenetic activation of PL CRFR1 neurons increased social novelty preference relative to controls in the threat-associated environment (**Fig. 5a,b**). Similarly, inhibition of PL OXTR neurons reversed familiarity preference, restoring preference for unfamiliar individuals (**Fig. 5c,d**). Manipulating either population was therefore sufficient to redirect social choice despite threat.

**Fig. 5:**
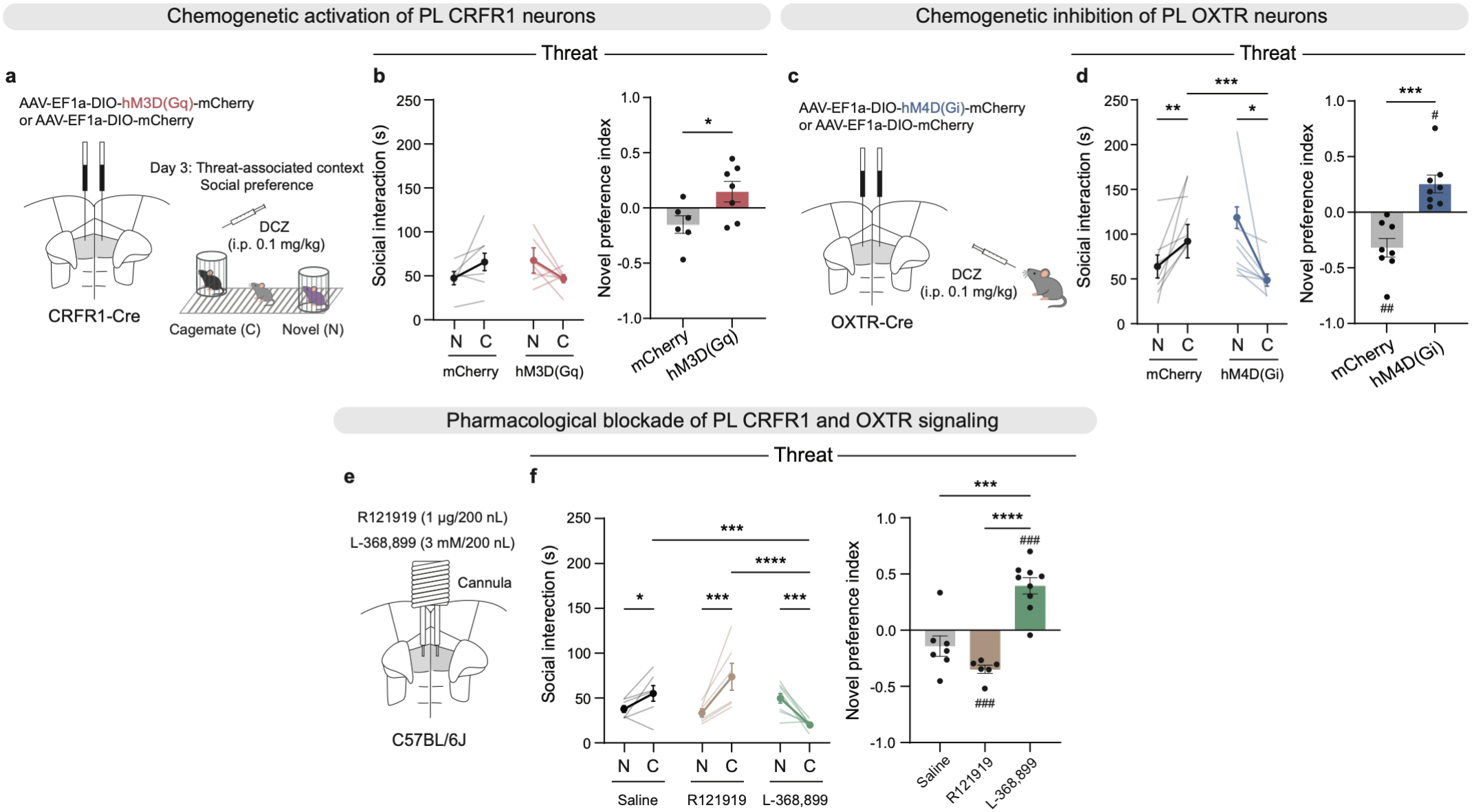
Opposing PL CRFR1 and OXTR systems regulate social choice under threat. **a**, Viral strategy for chemogenetic activation of PL CRFR1 neurons in CRFR1-Cre mice on Day 3 of the threat-associated social choice test. **b**, Chemogenetic activation of PL CRFR1 neurons increased social novelty preference in the threat-associated context (*N* = 6 mCherry and 7 hM3D(Gq) female mice; two-way RM ANOVA, interaction: *F*(1, 11) = 5.731, \**P* = 0.0356; two-sided unpaired *t*-test, \**P* = 0.0358). **c**, Viral strategy for chemogenetic inhibition of PL OXTR neurons in OXTR-Cre mice on Day 3 of the threat-associated social choice test. **d**, Chemogenetic inhibition of PL OXTR neurons shifted social preference from cagemates toward novel individuals in the threat-associated context (*N* = 8 mCherry and 8 hM4D(Gi) female mice; two-way RM ANOVA, interaction: *F*(1, 14) = 14.16, \*\**P* = 0.0021 with Šídák’s multiple-comparisons test; two-sided unpaired *t*-test, \*\*\**P* = 0.0002). **e**, Schematic of pharmacological blockade of PL CRFR1 and OXTR signaling in C57BL/6J mice on Day 3 of the threat-associated social choice test. **f**, Pharmacological blockade of PL OXTR, but not CRFR1, restored social novelty preference under threat (*N* = 7 saline, 6 R121919 and 9 L-368,899 female mice; two-way RM ANOVA, interaction: *F*(2, 19) = 21.91, \*\*\*\**P* < 0.0001 with Šídák’s multiple-comparisons test; one-way ANOVA, *F*(2, 19) = 27.98, \*\*\*\**P* < 0.0001 with Tukey’s multiple-comparisons test). Error bars indicate ±s.e.m. PL, prelimbic cortex; DCZ, deschloroclozapine; N, novel social; C, cagemate. \**P* < 0.05, \*\**P* < 0.01, \*\*\**P* < 0.001 and \*\*\**P* < 0.0001. ^#^*P* < 0.05 and ^###^*P* < 0.001 (two-sided one-sample *t*-tests against zero). Full statistical results are provided in **Supplementary Table 1**.

We next investigated whether the contribution of endogenous CRFR1 and OXTR signaling to social preference differs across environmental conditions. Whereas inhibiting PL CRFR1 signaling reduced novelty preference under safe conditions (**Fig. 2h**), this manipulation did not significantly alter social preference relative to controls under threat. In contrast, inhibiting OXTR signaling under threat reversed familiarity preference and restored novelty preference (**Fig. 5e,f**). Together, these findings suggest that flexible social choice arises from the context-dependent engagement of opposing prefrontal neuromodulatory systems.

## Discussion

Here, we identify opposing prefrontal CRF and OXT systems that bias social choice toward novelty and familiarity, respectively. Environmental threat reverses social preference within the same animals, accompanied by changes in OXT signaling and a reorganization of CRFR1 population activity. Manipulating either neuronal population redirects social choice toward novelty under threat, while receptor-level inhibition reveals context-dependent contributions of CRFR1 and OXTR signaling. Together, these findings reveal a prefrontal circuit mechanism through which opposing neuromodulatory systems enable flexible social choice.

Social novelty preference has traditionally served as a behavioral measure of social recognition, with greater investigation of unfamiliar individuals interpreted as evidence that familiar individuals are remembered. Yet recognizing an individual and deciding whether to interact with them are distinct processes. Previous studies have identified prefrontal populations that support recognition memory^21–23^ or regulate investigation of familiar individuals, thereby influencing novelty preference^5^. PL CRFR1 neurons make a distinct contribution to social choice. Inhibiting these neurons did not alter investigation of familiar or unfamiliar individuals when presented separately, but shifted preference when both were available simultaneously. This suggests that PL CRFR1 neurons influence the selection between competing social alternatives, rather than simply promoting or suppressing investigation of either individual. Such a role is consistent with evidence that prefrontal circuits integrate decision-relevant information to guide behavioral choices^24^. This framework extends to social partner selection, where the relative desirability of competing individuals can change with environmental experience.

Threat can reshape decision-making by altering the relative importance of exploration, potential rewards, and defensive priorities^25^. In the social domain, interactions with conspecifics can buffer responses to threat^26^, with the effectiveness of this buffering influenced by social familiarity^27^. Stress has also been shown to disrupt social novelty preference through impairments in recognition or social motivation^13,28^. The reversal of social preference following threat conditioning represents a distinct form of behavioral adaptation, suggesting that aversive experience can reorganize the priorities governing social choice.

Prefrontal populations encode diverse aspects of social information, including identity and familiarity, and the organization of these representations has been linked to social preference^23,29–31^. PL CRFR1 population activity distinguishes between novel and familiar individuals, with the relative geometry of these representations reflecting individual social preferences. When learned threat reversed social preference, the population continued to distinguish between novel and familiar individuals, but along a substantially different axis of population activity. This observation is consistent with broader principles of context-dependent population coding, in which flexible behavior is supported by changes in the organization of neural representations^24,32^. This reorganization was asymmetric, with relatively stable representations and more restricted population dynamics associated with familiar individuals. Environmental experience may therefore reshape social choice by differentially regulating the population dynamics associated with competing social alternatives, rather than altering the ability of prefrontal circuits to distinguish between them.

The restricted population dynamics associated with familiar interactions under threat may reflect OXT-mediated inhibition of PL CRFR1 neurons. The ability of OXT signaling to suppress the excitability of novelty-promoting CRFR1 neurons suggests that the opposing behavioral functions of these systems are embedded in their local circuit organization. Other features of prefrontal circuitry may reinforce this antagonism. OXTR-expressing interneurons produce CRF-binding protein that attenuates CRF-mediated excitation of pyramidal neurons in males but not females^15^, whereas CRF-expressing interneurons inhibit OXTR-expressing interneurons through GABAergic transmission in both sexes^19^. Such an architecture may allow recruitment of one system to constrain the behavioral contribution of the other. Although both receptor-expressing populations bidirectionally regulate social choice, the contributions of their cognate receptors differ across environmental conditions. Behavioral flexibility may therefore arise through differential neuromodulatory engagement of an established opponent circuit.

The contribution of prefrontal neuromodulatory systems to social choice appears to differ between sexes. Despite comparable CRF-CRFR1 circuitry and social novelty preference in males and females, differential CRF signaling and CRFR1 neuronal responses during social choice, as well as the behavioral effects of CRFR1 neuronal inhibition, were observed in females but not males. This pattern suggests that sex-dependent regulation of social choice may arise from differential recruitment of endogenous CRF signaling within a shared circuit architecture. Previous studies have shown that prefrontal OXTR-expressing interneurons regulate social behavior in females and anxiety-related behavior in males^14,15^, whereas prefrontal CRF neurons regulate general novelty exploration in males^19^. Such functional specialization may reflect differences in the social and ecological pressures faced by males and females. In wild house mice, females selectively establish cooperative relationships with familiar individuals^35,36^, the benefits of which vary with social and environmental circumstances^36,37^. The ability to flexibly adjust preferences between unfamiliar and established social partners may therefore carry particular adaptive value in females.

## Methods

### 1. Animals

CRFR1-Cre (generously provided by Dr. Larry Zweifel, University of Washington) and OXTR-Cre (The Jackson Laboratory, stock no. 031303) mice were bred in-house at Northwestern University and maintained on a C57BL/6J background. Both homozygous and heterozygous mice from each Cre line were used. Wild-type C57BL/6J mice were obtained from The Jackson Laboratory. All experiments were conducted using male and female mice aged 10-13 weeks at the start of testing. Mice were group-housed (4-5 per cage) under a 12 h reverse light/dark cycle (lights on at 21:00) at 24 °C and 40% relative humidity, with ad libitum access to food and water. Sample sizes are indicated in the corresponding figure legends. All experimental procedures were approved by the Institutional Animal Care and Use Committee (IACUC) at Northwestern University and conducted in accordance with the National Institutes of Health Guide for the Care and Use of Laboratory Animals.

### 2. Viral injections and surgical procedures

Mice were anesthetized with isoflurane (2% induction, 1.5% maintenance) and placed in a stereotaxic frame (RWD Life Science). Body temperature was maintained using a heating pad. Stereotaxic coordinates were determined using an online mouse brain atlas (https://labs.gaidi.ca/mouse-brain-atlas). All coordinates were measured relative to bregma. Viral vectors were injected into the prelimbic cortex (PL; anterior-posterior (AP): +1.9, medial-lateral (ML): ±0.35, dorsal-ventral (DV): - 1.9 mm).

For CRF and OXT sensor recordings, AAV9-hSyn-CRF3.0 (2 × 10^13^ vg ml^−1^; BrainVTA) or AAV2/9-hSyn-OXT1.9 (5.5 × 10^12^ vg ml^−1^; BrainVTA) was unilaterally injected into the PL (300 nl; AP, +1.9 mm; ML, +0.35 mm; DV, -1.9 mm). Optic fibers (200 and 300 µm in diameter for CRF and OXT recordings, respectively; 0.37 numerical aperture; 1.25 mm ferrule) were implanted 0.2 mm above the injection site. Optic fibers were secured to the skull using adhesive cement (C&B Metabond; Parkell) and subsequently reinforced with black cranioplastic cement (Ortho-Jet; Lang).

For calcium imaging, AAV9-syn-FLEX-jGCaMP8f-WPRE (≥1 × 10^13^ vg ml^−1^; Addgene) was diluted 1:3 in phosphate-buffered saline (PBS), and 300 nl of the diluted viral suspension was unilaterally injected into the PL. A gradient-index (GRIN) lens (0.5 mm in diameter and 4 mm in length) was implanted above the ipsilateral PL (DV, -1.7 mm).

For chemogenetic manipulation, Cre-dependent inhibitory AAV2-hSyn-DIO-hM4D(Gi)-mCherry (1.6 × 10^13^ gc ml^−1^; Addgene), excitatory AAV5-hSyn-DIO-hM3D(Gq)-mCherry (1.8 × 10^13^ vg ml^−1^; Addgene) or control AAV2-hSyn-DIO-mCherry-WPRE (2 × 10^12^ vg ml^−1^; BrainVTA) was bilaterally injected into the PL (AP, +1.9 mm; ML, ±0.35 mm; DV, -1.9 mm). Injection volumes were 350 nl per hemisphere for chemogenetic inhibition and 300 nl per hemisphere for chemogenetic activation. Control mice received an equivalent volume of the control virus.

For ex vivo electrophysiological recordings, AAV2-EF1α-DIO-EYFP-WPRE-pA (6.5 × 10^12^ vg ml^−1^; UNC Vector Core) was bilaterally injected into the PL (300nl; AP, +1.9 mm; ML, ±0.35 mm; DV, -1.9 mm).

All viral injections were delivered at a rate of 1 nl s^−1^. Injection needles were left in place for 10 min after infusion to allow viral diffusion before slow withdrawal. Control and experimental mice were randomly distributed across cages to minimize potential cage-specific effects. Mice were allowed to recover for 3-5 weeks after surgery before behavioral testing.

Viral expression and the placement of GRIN lenses, optic fibers and infusion cannulae were verified histologically following completion of the experiments. Animals with incorrect targeting were excluded from subsequent analyses (**Extended Data Fig. 8**).

### 3. Chemogenetic manipulation

For chemogenetic inhibition or activation of PL CRFR1 and OXTR neurons, mice expressing hM4Di or hM3Dq received an intraperitoneal injection of deschloroclozapine (DCZ; 0.1 mg kg^−1^) 30 min before behavioral testing. Control mice expressing a fluorescent reporter received the same dose of DCZ. DCZ was prepared from a 10 mg ml^−1^ stock solution in ethanol and diluted in saline before administration.

### 4. Fiber photometry recording and analysis

Fiber photometry was performed to monitor CRF and OXT sensor fluorescence in the PL during behavioral testing. Mice were habituated to handling and optical patch cord attachment once daily for 3 consecutive days before testing. Fluorescence signals were acquired using a fiber photometry system (R821/FR-21; RWD Life Science) with 470 nm excitation at 35 µW measured at the fiber tip. Signals were recorded at 30 Hz.

Fluorescence data were analyzed using custom MATLAB scripts. For each mouse, the 470-nm fluorescence signal was normalized to a Z-score using the mean and standard deviation of the entire recording session: Z = (F(t) - μ)/σ, where F(t) represents the fluorescence intensity at time t, and μ and σ represent the mean and standard deviation of the entire recording, respectively. For event-aligned analyses, the first three social interaction bouts lasting ≥1 s were selected for each mouse and interaction condition. Z-scored fluorescence traces were aligned to interaction onset within a −6 to +6 s window. The three event-aligned traces were averaged for each mouse, and group responses were calculated as the mean ± s.e.m. across mice.

### 5. Miniscope recording and calcium imaging analysis

#### 5.1. Calcium imaging data acquisition and processing

Following 5 weeks of postsurgical recovery, mice were habituated to miniscope attachment once daily for 3 consecutive days before recording. Calcium imaging was performed using an nVoke miniscope system (Inscopix), with recordings initiated by a TTL trigger and maintained throughout each behavioral session. The miniscope was connected to an active commutator (Inscopix) to permit unrestricted movement.

Raw calcium imaging videos were preprocessed using Inscopix Data Acquisition Software (IDAS; Inscopix). Videos were spatially downsampled fourfold, cropped and motion-corrected using the first frame as a reference. Preprocessed recordings were exported as TIFF stacks and converted to 8 bit format using Fiji. Neuronal spatial footprints and fluorescence traces were subsequently extracted in MATLAB using constrained non-negative matrix factorization for microendoscopic data (CNMF-E)^38^, with non-negativity constraints on temporal components removed to preserve negative fluorescence transients. All extracted neurons were visually curated by experimenters blinded, and neurons exhibiting abnormal spatial morphology or calcium traces were excluded from subsequent analyses.

#### 5.2. Longitudinal cell registration

To track the same PL CRFR1 neurons across safe and threat-associated contexts, neuronal spatial footprints extracted using CNMF-E were manually registered across recording sessions. Individual neurons were identified across sessions based on their spatial location and footprint morphology. Longitudinal analyses of neuronal activity and population dynamics were restricted to neurons that could be unambiguously matched across both sessions.

#### 5.3. Population-level mean response calculation

Fluorescence traces extracted using CNMF-E were Z-score normalized for each neuron using the mean and standard deviation of its fluorescence signal across the entire recording session. Social interaction events were identified from behavioral recordings and aligned to the corresponding calcium imaging data. For each mouse, the first three interaction bouts lasting ≥1 s were selected separately for novel and familiar (or cagemate) stimulus mice. Neuronal activity was aligned to interaction onset within a -2 to +2 s window. For each neuron, event-aligned Z-scored traces were averaged across the three selected interactions to obtain a mean response for each condition. Population responses were calculated by averaging neuronal activity within each mouse, followed by calculation of the group mean ± s.e.m.

#### 5.4. Neural trajectory analysis

To visualize population-level neural dynamics during social interactions, whole-session Z-scored calcium activity was averaged across the first three qualifying interaction bouts for each neuron and condition and concatenated across animals to construct population activity matrices. Principal component analysis (PCA) was performed globally across conditions within each behavioral assay using custom MATLAB scripts. For the three-chamber test, responses during novel and familiar social interactions were used to construct a common PCA space. For the threat-associated social choice test, responses of co-registered neurons during interactions with novel and cagemate mice on Day 1 and Day 3 were used to construct a common PCA space. Population trajectories were visualized within the first two principal components and smoothed using a five-point Gaussian window. Trajectory length was calculated as the sum of Euclidean distances between consecutive time points in the unsmoothed PC1-PC2 space. A leave-one-animal-out procedure was performed by iteratively excluding all neurons from one animal, recomputing PCA and recalculating trajectory length using the remaining animals.

#### 5.5 Clustering

To identify neuronal subpopulations with distinct response profiles during social interactions, event-aligned calcium responses to novel and familiar individuals were concatenated for each neuron to generate a matrix in which rows represented individual neurons and columns represented time points. PCA was performed on this matrix, and k-means clustering was applied to the scores of the first three principal components to identify six neuronal clusters. Within each cluster, Z-scored calcium response traces were averaged separately for novel and familiar interactions and expressed as the mean ± s.e.m. across neurons.

#### 5.6 Population-state displacement analysis

To quantify the relative displacement of neuronal population states associated with novel and familiar social interactions, Z-scored calcium activity was organized into a matrix for each mouse, with rows representing time points and columns representing individual neurons. Time points were classified as novel interaction, familiar interaction or non-interaction. PCA was performed on the combined activity matrix to represent all three behavioral states within a common population space. The centroid of each behavioral state was calculated by averaging the corresponding PC scores across time points in the first three principal components. Population-state displacement was quantified as the Euclidean distance between each social interaction centroid and the non-interaction centroid. Relative population-state displacement was calculated by subtracting familiar-associated displacement from novel-associated displacement and was correlated with the social preference index across mice.

#### 5.7 Population decoding analysis

Novel and cagemate interactions were decoded from PL CRFR1 neurons co-registered across Day 1 and Day 3 of the threat-associated social choice test using custom Python scripts. Manually scored interaction bouts (30 Hz) were mapped to calcium imaging frames (10 Hz) with valid position tracking. For within-day decoding, bouts for each stimulus mouse were ordered in time and partitioned into three disjoint folds per mouse. In each fold, one third of the bouts were held out for testing, and training frames within 2 s of any held-out bout were excluded. For cross-day decoding, classifiers were trained on all interaction frames from one day and tested on the three bout folds of the other day.

Activity in each fold was Z-scored using the training set and classified with L2-regularized logistic regression (C = 0.1). For single-animal decoding, frames were weighted so that both stimulus mice and each bout within a stimulus mouse contributed equally, and balanced accuracy was averaged across folds. To construct a pseudopopulation across mice, training and test population vectors were assembled separately from each mouse’s disjoint training bouts and held-out test bouts, respectively. Each training population vector for a given stimulus condition was formed by randomly selecting a training bout in each mouse, drawing one frame from that bout, and concatenating the neurons across mice (200 vectors per condition). Test population vectors were constructed in the same manner exclusively from the held-out test bouts in each mouse (200 vectors per condition), and balanced accuracy was averaged across folds and 10 resampling repeats. To control for arena side, frames outside both cup zones (at least 2 cm from the chamber midline and at least 2 s from any interaction bout) were used in each mouse and fold to fit a logistic classifier for left versus right side, and the fitted left-right axis was projected out of the activity before within-day partner decoding. Statistical significance was assessed using a one-sided Monte Carlo label-permutation test (1,000 permutations of novel and cagemate labels across intact bouts within each mouse and day).

### 6. Ex vivo whole-cell patch-clamp electrophysiology

CRFR1-Cre mice were injected to label PL CRFR1 neurons for whole-cell patch-clamp recordings. Following 2 weeks of recovery, mice were anesthetized with sodium pentobarbital (200 mg kg^−1^, intraperitoneally), mice were transcardially perfused with ice-cold N-methyl-D-glucamine (NMDG)-based cutting solution equilibrated with 95% O_2_/5% CO_2_. The cutting solution contained (in mM): 93 NMDG, 2.5 KCl, 1.2 NaH_2_PO_4_, 30 NaHCO_3_, 20 HEPES, 25 glucose, 5 sodium ascorbate, 3 sodium pyruvate, 5 N-acetylcysteine, 0.5 CaCl_2_ and 10 MgSO_4_ (297–298 mOsm, pH 7.30-7.32). Immediately after brain extraction, 300-μm coronal slices containing the PL were prepared in NMDG-based cutting solution using a vibrating microtome (VT1000S, Leica Biosystems). Slices underwent an initial recovery period of 10-15 min at 32°C in oxygenated NMDG-based solution, followed by incubation at 24°C in oxygenated HEPES-based artificial cerebrospinal fluid (ACSF) containing (in mM): 92 NaCl, 2.5 KCl, 1.2 NaH_2_PO_4_, 30 NaHCO_3_, 20 HEPES, 25 glucose, 5 sodium ascorbate, 3 sodium pyruvate, 5 N-acetylcysteine, 2 CaCl_2_ and 2 MgSO_4_ (299-301 mOsm, pH 7.30-7.32).

For electrophysiological recordings, slices were transferred to a recording chamber and continuously superfused at 2-3 ml min^−1^ with oxygenated ACSF maintained at 31°C. Recording ACSF contained (in mM): 113 NaCl, 2.5 KCl, 1.2 MgSO_4_, 2.5 CaCl_2_, 1 NaH_2_PO_4_, 26 NaHCO_3_, 20 glucose, 3 sodium pyruvate and 1 sodium ascorbate (299-301 mOsm, pH 7.30-7.32). Labeled PL layer 2/3 CRFR1 neurons were identified using an upright microscope (Eclipse FN1, Nikon) equipped with fluorescence and differential interference contrast optics.

Whole-cell patch-clamp recordings were performed using glass pipettes with resistances of 3-5 MΩ containing a potassium gluconate-based internal solution (in mM: 125 potassium gluconate, 4 NaCl, 10 HEPES, 4 MgATP, 0.3 Na-GTP and 10 Na-phosphocreatine; 280-290 mOsm, pH 7.30-7.32). Electrophysiological signals were acquired using a MultiClamp 700B amplifier and a Digidata 1440A digitizer at a sampling rate of 10 kHz with Clampex v.10.6 software (Molecular Devices). Only recordings with access resistance below 20 MΩ and changes in access resistance not exceeding 20% were included in the analysis.

To evaluate the effects of oxytocin receptor activation on intrinsic excitability, current-clamp recordings were obtained from the same neurons before and after bath application of the selective oxytocin receptor agonist [Thr^4^,Gly^7^]-oxytocin (TGOT; 1 μM; MedChemExpress, cat. no. HY-P3467, lot no. 796305). Recordings were obtained before and after 12 min of TGOT bath application. Neuronal excitability was characterized using a series of 500-ms current steps ranging from -120 to +500 pA in 20-pA increments at a holding potential of -70 mV. Input-output relationships were constructed by quantifying the number of action potentials elicited at each current step. Rheobase was determined as the lowest injected current sufficient to evoke an action potential, and input resistance was calculated from the steady-state voltage deflection elicited by the -120-pA current step. Resting membrane potential, input resistance, rheobase and action potential firing were quantified under baseline and TGOT conditions. Resting membrane potential and input resistance were analyzed using Clampfit v.10 (Molecular Devices), and firing properties were analyzed using Stimfit.

### 7. Cannula implantation and Intranasal administration

Bilateral guide cannula (RWD Life Science) was implanted above the PL (AP: +1.9, ML: 0.0, DV: -1.7 mm). Guide cannula was secured with dental cement, and dummy cannula (RWD Life Science) was inserted to maintain patency. Mice were allowed to recover for 1 week after surgery and habituated to handling and infusion procedures before behavioral testing. The CRFR1 antagonist R121919 hydrochloride (6530; Tocris Bioscience) and OXTR antagonist L-368,899 hydrochloride (26-411-0; Fisher scientific) were prepared in 0.9% saline at the indicated concentrations. Drugs were delivered bilaterally into the PL (200 nl per hemisphere) through internal cannula (RWD Life Science) at a rate of 0.05 μl min^−1^. Following infusion, internal cannula remained in place for 5 min to minimize backflow before withdrawal. Mice were returned to their home cages, and behavioral testing began 10 min later. Control mice received an equivalent volume of 0.9% saline using the same procedure.

### 8. Behavioral assays

All behavioral experiments were conducted between 09:00 and 18:00 during the dark phase of the light/dark cycle. Mice were acclimated to the behavioral testing room for at least 30 min before each session and randomly assigned to experimental groups. Unless otherwise specified, behavioral testing was performed under dim red light (15 lux). Behavioral apparatuses were cleaned with 75% ethanol between subjects. Experimenters were blinded to experimental group assignments during behavioral testing and data analysis.

#### 8.1. Three-chamber social preference test

Three-chamber social preference was assessed in a rectangular 3-chamber apparatus (58 cm × 24 cm × 18 cm) equipped with two wire cups positioned at opposite ends. Mice were first habituated to the chamber containing two empty wire cups for 5 min. During the sociability phase, an unfamiliar stimulus mouse was placed under one wire cup, while the opposite cup remained empty. Mice were allowed to freely explore the chamber for 5 min. During the social preference phase, the previously encountered mouse (familiar) and a new unfamiliar mouse (novel) were placed under separate wire cups, and mice were allowed to explore for an additional 5 min. All three phases were conducted consecutively without interphase intervals. Stimulus mice were age- and sex-matched to the test mice, and stimulus locations were counterbalanced across animals to control for potential side bias. The chamber was cleaned with 70% ethanol between phases and subjects to minimize residual olfactory cues. Behavior was video-recorded and analyzed using EthoVision XT (version 17; Noldus Information Technology). Social interaction was quantified as the time spent within a predefined interaction zone extending 8 cm from each wire cup, based on the center point of the test mouse. Total distance traveled and mean velocity were measured to assess locomotor activity. Social preference was calculated as a preference index: (T_novel_ − T_familiar_)/(T_novel_ + T_familiar_), where T_novel_ and T_familiar_ represent the time spent in the novel and familiar interaction zones, respectively.

#### 8.2. Threat-associated social choice test

Threat-associated social choice was assessed in a shuttle box (Med Associates) over 3 consecutive days. On day 1, mice were habituated to the apparatus containing two empty wire cups for 10 min, immediately followed by a 10 min social preference test without an interphase interval. During the preference test, a novel mouse and a cagemate were placed under separate wire cups. On day 2, mice were returned to the same apparatus containing two empty wire cups and received five footshocks (0.5 mA, 1 s) with an intershock onset interval of 80 s during a 10 min. On day 3, mice underwent a 10 min social preference test without prior habituation, using a new novel mouse and the same cagemate presented on day 1. All behavioral videos were recorded using a camera connected to the fiber photometry system (R821/FR-21; RWD Life Science). Novel stimulus mice were age- and sex-matched to the experimental mice, and their positions were randomized across testing days to minimize potential side bias. Social interaction was defined as active investigation of the stimulus mice through the wire cups, including sniffing, nose-directed contact and climbing on the cups. Interaction durations were manually scored by experimenters blinded to experimental conditions. Social preference was calculated as described above.

#### 8.3. Novel object test

The novel object test was conducted in a rectangular 3-chamber apparatus (58 cm × 24 cm × 18 cm). Mice were first habituated to the empty chamber for 5 min. During the familiarization phase, two identical cylindrical objects (5 cm in diameter x 10 cm) were placed at opposite ends of the chamber, and mice were allowed to explore freely for 5 min. For novel object test, one of the cylindrical objects was replaced with a novel rectangular object (5 cm × 5 cm × 10 cm), and mice were tested for 5 min without a designated retention interval. The location of the novel object was counterbalanced across animals to minimize potential side bias. The chamber and objects were cleaned with 70% ethanol between phases and between animals to minimize olfactory cues. All behavioral sessions were video-recorded and analyzed using EthoVision XT (Noldus Information Technology). Object exploration was quantified as the time spent within a predefined 10 cm interaction zone surrounding each object. Total distance traveled and mean velocity were also measured to assess locomotor activity. Novel object preference was quantified using a same preference index calculated.

#### 8.4. Social memory test

Social memory was assessed using a five-trial social habituation and dishabituation paradigm. Following habituation to a homecage, mice were repeatedly exposed to the same intruder mouse across four consecutive trials (Trial 1-Trial 4), each lasting 5 mins, without an intertrial interval. During Trial 5, the resident mouse was exposed to an unfamiliar intruder for 5 mins.

Social investigation was quantified using SLEAP, a deep learning-based markerless pose-tracking framework. Behavioral videos were acquired at 60 frames per second using an overhead camera positioned at a fixed height above the home cage. Body landmarks of the resident and stimulus mice were manually annotated in training frames to train a top-down pose-estimation model. The trained model was subsequently applied to behavioral videos to track individual body landmarks throughout each session.

Social investigation was identified based on the relative distance and orientation of the resident mouse toward the stimulus mouse. Frames satisfying predefined distance (≤80 pixels) and angular (≤135°) thresholds were classified as social investigation. Social investigation time was calculated for each trial by summing the duration of frames meeting these criteria. Pose-tracking accuracy and animal identity assignments were visually verified, and automated quantification of social investigation was validated against manual behavioral scoring.

### 9. Immunohistochemistry, imaging, and analyses

Mice were deeply anesthetized with isoflurane and perfused with 20 ml of PBS, followed by 10 ml of 4% paraformaldehyde (PFA). Brains were extracted and postfixed in 4% PFA overnight at 4 °C, then transferred to 30% sucrose in PBS for cryoprotection at 4 °C. After at least 3 days, brains that had fully submerged in the sucrose solution were sectioned coronally at 40 µm using a microtome (HM 450; Thermo Fisher Scientific). For CRF and OXT sensor experiments, brain sections were immunostained for GFP to visualize sensor expression. Sections were washed in PBS and incubated in blocking solution (5% normal donkey serum and 0.3% Triton X-100 in PBS) for 2 h at room temperature, followed by incubation with a rabbit anti-GFP primary antibody (1:1000 in PBS; Thermo Fisher Scientific, A11122) overnight at 4 °C. After three washes in PBS, sections were incubated with an Alexa Fluor 488-conjugated donkey anti-rabbit IgG secondary antibody (1:2000 in PBS; Thermo Fisher Scientific, A21206) for 3 h at room temperature on a shaker. Sections were subsequently washed in PBS, mounted onto glass slides and coverslipped using DAPI Fluoromount-G mounting medium (Electron Microscopy Sciences). Brain sections were examined using a fluorescence microscope (BZ-X800; KEYENCE) with a 4x objective to verify viral expression and GRIN lens, optic fiber or cannula placement.

### 10. Statistical analyses

Statistical analyses were performed using GraphPad Prism (v.10.0) and MATLAB (R2025a). Data are presented as mean ±s.e.m. Sample sizes and statistical tests are specified in the corresponding figure legends. Comparisons between two groups were performed using paired or unpaired t-tests. One-sample t-tests were used to compare group means against theoretical values. Comparisons involving multiple groups or experimental factors were analyzed using one-way analysis of variance (ANOVA) by Tukey’s multiple-comparisons test, or two-way ANOVA with repeated measures by Šídák’s multiple comparisons tests. Relationships between variables were assessed using Pearson’s correlation analysis. All statistical tests were two-sided except the one-sided permutation tests in **Extended Data Fig. 7**, and statistical significance was defined as *P* < 0.05.

## Data Availability

Raw values associated with each figure panel can be found in the source data files.

## Code Availability

Custom code used for data analysis is available from the corresponding author upon reasonable request and will be made publicly available upon publication.

## Acknowledgments

We thank Dr. Larry Zweifel for generously providing CRFR1-Cre mice. We thank Dr. Marcus Benna for insightful discussions on data analysis. This work was supported by US National Institutes of Health (NIH) grants R00AA029180 and R01MH139476 (to R.R.P.) and R00DA055111 and R01AA031656 (to H.L.); the Whitehall Foundation (2026-05-132 to R.R.P. and 2024-12-037 to H.L.); and a Brain & Behavior Research Foundation Young Investigator Grant (32040 to H.L.). C.E.C. was supported by an NIH predoctoral fellowship (F31MH146025). F.H.T. was supported by the Shanahan Family Foundation Fellowship at the Interface of Data and Neuroscience at the Allen Institute and the University of Washington, supported in part by the Allen Institute.

## Author Contributions

D.J. and R.R.P. conceived of the project and designed the experiments. R.R.P. supervised the experiments. D.J., W.G., A.M., and A.P.F.W. performed stereotaxic surgeries. D.J., F.S.M. and C.E.C. performed behavioral experiments. A.P.F.W. performed patch-clamp experiments. E.K. assisted with experiments and performed behavioral scoring. D.J. performed calcium imaging and fiber photometry experiments. D.J. and E.K. performed histological verifications. D.J., G.M.P., and R.R.P. analyzed the data. F.H.T. performed computational decoding analyses. F.S.M. performed SLEAP automated pose tracking analysis. H.L. made additional intellectual contributions. D.J. and G.M.P. graphed the data. D.J. prepared all figures. D.J. and R.R.P. wrote the manuscript. All authors contributed to editing the manuscript.

## Competing Interests

The authors declare no competing interests.

## Extended Data Figures and Tables

**Extended Data Fig. 1:**
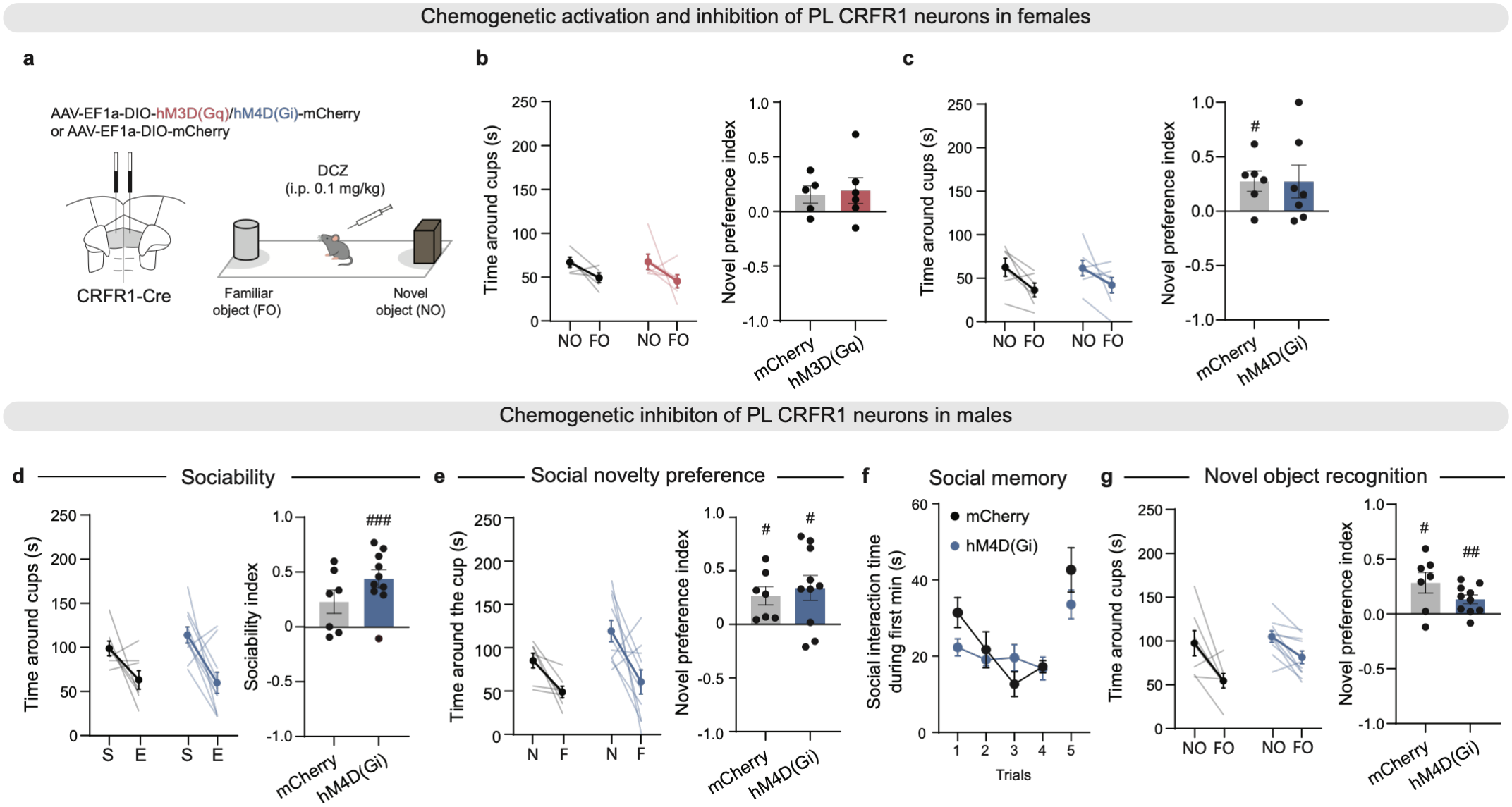
PL CRFR1 neuronal manipulation does not alter novel object recognition in females, and inhibition does not alter social behavior in males. **a**, Viral strategy for chemogenetic activation and inhibition of PL CRFR1 neurons in CRFR1-Cre mice and schematic of the novel object recognition test. **b**, Chemogenetic activation of PL CRFR1 neurons did not affect novel object recognition in females. (*N* = 5 mCherry and 6 hM3D(Gq) female mice). **c**, Chemogenetic inhibition of PL CRFR1 neurons did not affect novel object recognition in females (*N* = 6 mCherry and 7 hM4D(Gi) female mice; two-way RM ANOVA, main effect of object: *F*(1, 11) = 8.701, \**P* = 0.0132). **d, e**, Chemogenetic inhibition of PL CRFR1 neurons did not affect sociability in males (*N* = 7 mCherry and 10 hM4D(Gi) male mice; two-way RM ANOVA, main effect of social: *F* (1, 15) = 13.08, \*\**P* = 0.0025) and social novelty preference (*N* = 7 mCherry and 10 hM4D(Gi) male mice; two-way RM ANOVA, main effect of social: *F* (1, 15) = 11.27, \*\**P* = 0.0043, main effect of chemogenetic: *F* (1, 15) = 5.629, \**P* = 0.0315). **f**, Chemogenetic inhibition of PL CRFR1 neurons did not affect social memory in males (*N* = 7 mCherry and 10 hM4D(Gi) male mice; two-way RM ANOVA, main effect of trials: *F* (2.575, 38.62) = 18.43, \*\*\*\**P* < 0.0001). **g**, Chemogenetic inhibition of PL CRFR1 neurons did not affect novel object recognition in males (*N* = 7 mCherry and 10 hM4D(Gi) male mice; two-way RM ANOVA, main effect of object: *F* (1, 15) = 19.99, \*\*\**P* = 0.0004). Error bars indicate ±s.e.m. E, empty; S, social; N, novel; F, familiar; NO, novel object; FO, familiar object; PL, prelimbic cortex; DCZ, deschloroclozapine. ^#^*P* < 0.05, ^##^*P* < 0.01 and ^###^*P* < 0.001 (two-sided one-sample *t*-tests against zero). Full statistical results are provided in **Supplementary Table 1**.

**Extended Data Fig. 2:**
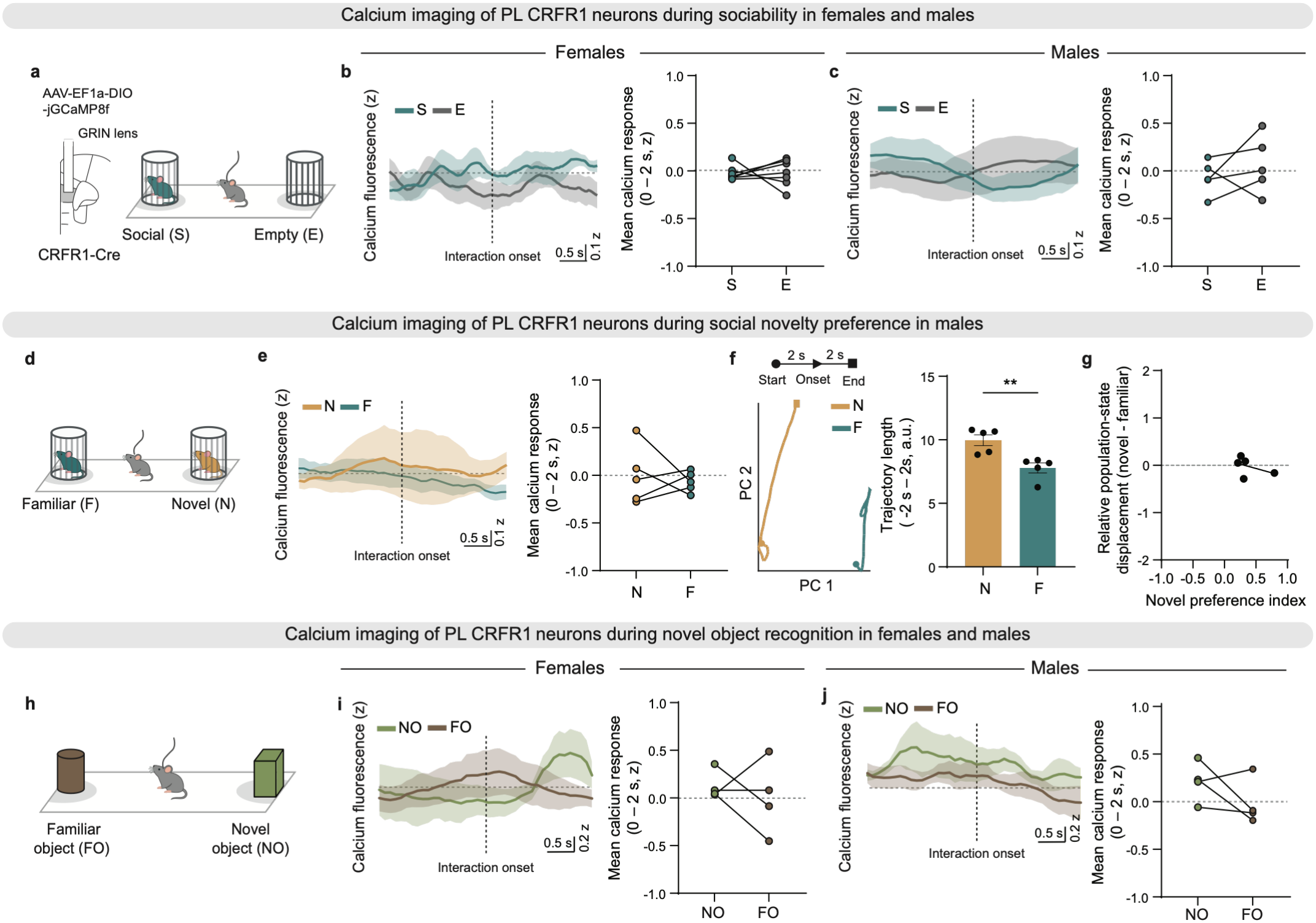
PL CRFR1 neuronal activity does not differentiate social from nonsocial stimuli or novel from familiar objects in either sex, nor novel from familiar conspecifics in males. **a**, Viral strategy and GRIN lens implantation for monitoring PL CRFR1 neuronal activity and schematic of the sociability test. **b, c**, PL CRFR1 neuronal activity aligned to the onset of social and empty cup interactions in females (*n* = 76 neurons/*N* = 7 female mice) and males (*n* = 46 neurons/*N* = 5 male mice). Mean calcium responses did not differ between social and empty cup interactions in either sex. **d**, Schematic of the social novelty preference test. **e**, PL CRFR1 neuronal activity aligned to the onset of novel and familiar social interactions in male mice. Mean calcium responses did not differ between novel and familiar social interactions (*n* = 44 neurons/*N* = 5 male mice). **f**, PL CRFR1 population trajectories during novel and familiar social interactions (left), with greater trajectory lengths during novel than familiar interactions in male mice (right; *n* = 44 neurons/*N* = 5 male mice; two-sided paired *t*-test, \*\**P* = 0.008). **g**, Relative population-state displacement did not correlate with social novelty preference index in male mice (*N* = 5 male mice). **h**, Schematic of the novel object recognition test. **i, j**, PL CRFR1 neuronal activity aligned to the onset of novel and familiar object interactions in females and males. Mean calcium responses did not differ between novel and familiar object interactions in either sex (*n* = 29 neurons/*N* = 4 female mice; *n* = 50 neurons/*N* = 4 male mice). Error bars and shaded areas indicate ±s.e.m. E, empty; S, social; N, novel; F, familiar; NO, novel object; FO, familiar object; PL, prelimbic cortex; PC, principal component. *\*\*P* < 0.01. Full statistical results are provided in **Supplementary Table 1**.

**Extended Data Fig. 3:**
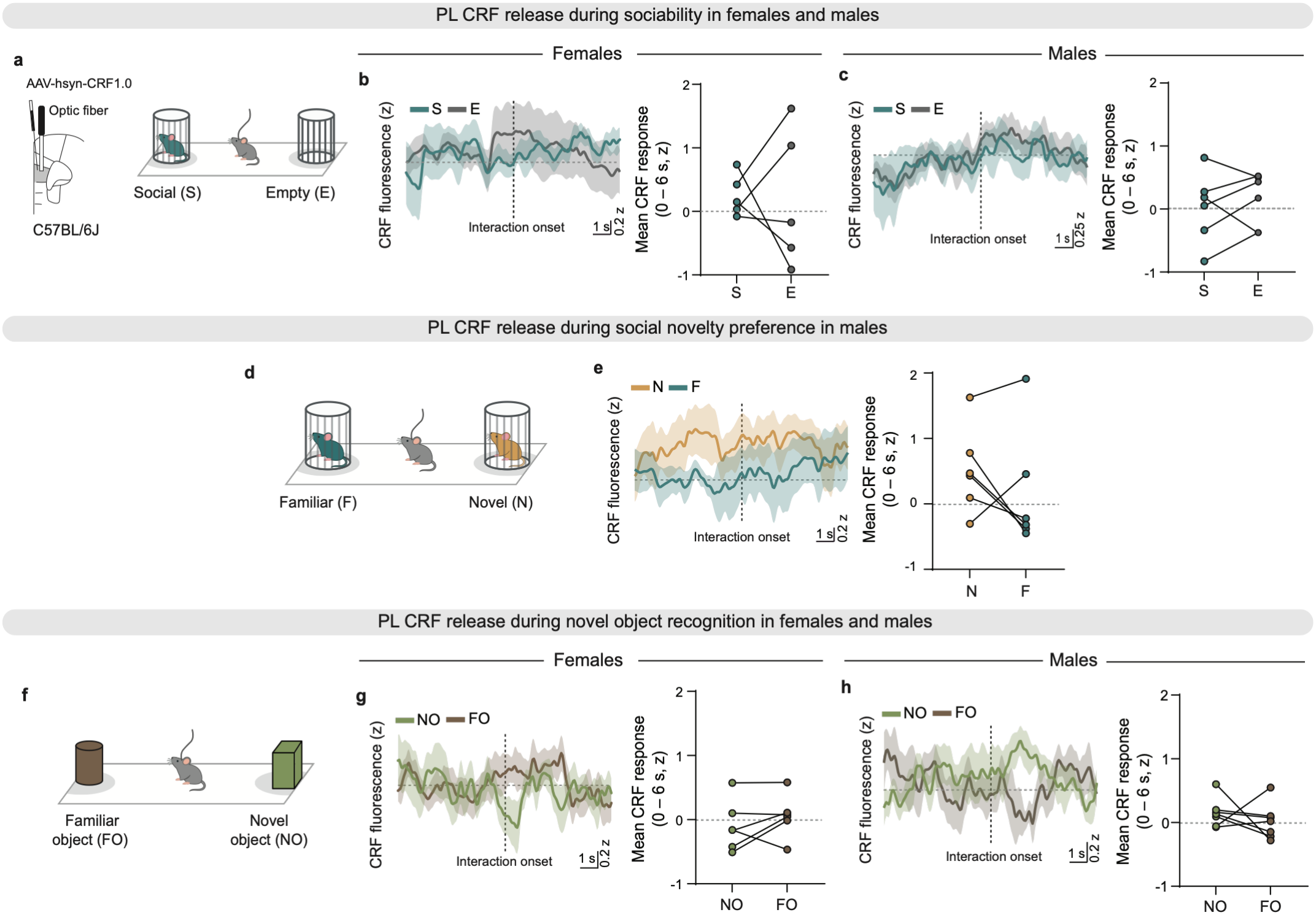
PL CRF release does not differentiate social from nonsocial stimuli or novel from familiar objects in either sex, nor novel from familiar conspecifics in males. **a**, Viral strategy and optic fiber implantation for monitoring CRF release in the PL and schematic of the sociability test. **b, c**, PL CRF release aligned to the onset of social and empty cup interactions in females (**b**, *N* = 5 female mice) and males (**c**, *N* = 6 male mice). PL CRF release did not differ between social and empty cup interactions in either sex. **d**, Schematic of the social novelty preference test. **e**, PL CRF release did not differ between novel and familiar social interactions (*N* = 6 male mice). **f**, Schematic of the novel object recognition test. **g, h**, PL CRF release aligned to the onset of novel and familiar object interactions in females (**g**, *N* = 6 female mice) and males (**h**, *N* = 7 male mice). PL CRF release did not differ between novel and familiar object interactions in either sex. Error bars and shaded areas indicate ±s.e.m. E, empty; S, social; N, novel; F, familiar; NO, novel object; FO, familiar object; PL, prelimbic cortex. Full statistical results are provided in **Supplementary Table 1**.

**Extended Data Fig. 4:**
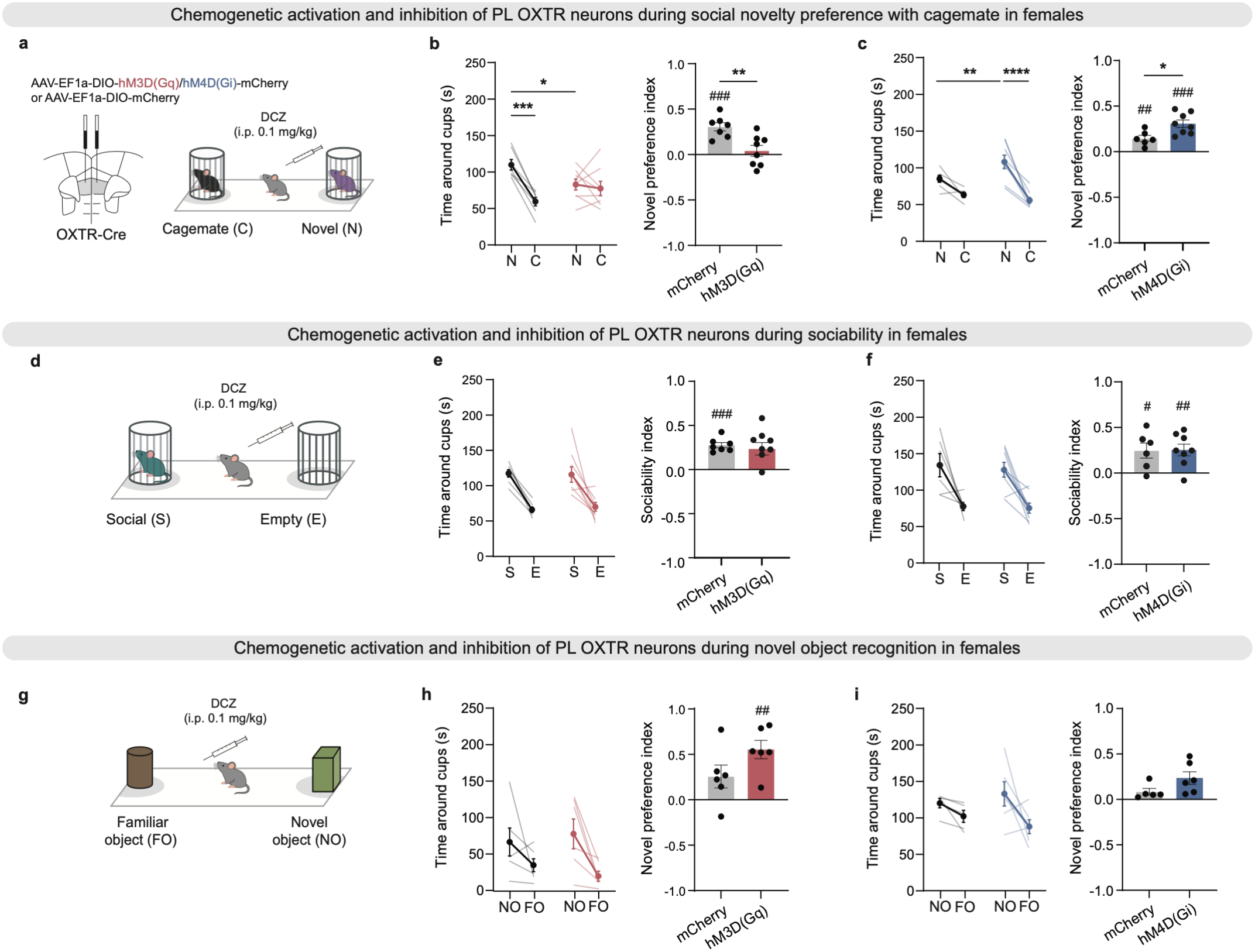
PL OXTR neurons regulate social novelty preference without altering sociability or object recognition in females. **a**, Viral strategy for chemogenetic activation and inhibition of PL OXTR neurons in OXTR-Cre mice and schematic of social novelty preference test using a novel mouse and a cagemate. **b**, Chemogenetic activation of PL OXTR neurons reduced social novelty preference in female mice (*N* = 7 mCherry and 8 hM3D(Gq) female mice; two-way RM ANOVA, interaction: *F*(1, 13) = 12.83, \*\**P* = 0.0033 with Šídák’s multiple-comparisons test; two-sided unpaired *t*-test, \*\**P* = 0.0037). **c**, Chemogenetic inhibition of PL OXTR neurons increased social novelty preference in female mice (*N* = 6 mCherry and 8 hM4D(Gi) female mice; two-way RM ANOVA, interaction: *F*(1, 12) = 7.288, \**P* = 0.0193 with Šídák’s multiple-comparisons test; two-sided unpaired *t*-test, \**P* = 0.013). **d**, Schematic of the sociability test. **e, f**, No effect of chemogenetic activation (**e**, *N* = 7 mCherry and 8 hM3Dq female mice; two-way RM ANOVA, main effect of social: *F*(1, 13) = 41.51, \*\*\*\**P* < 0.0001) or inhibition (**f**, *N* = 6 mCherry and 8 hM4Di female mice; two-way RM ANOVA, main effect of social: *F*(1, 12) = 20.75, \*\*\**P* = 0.0007) of PL OXTR neurons on sociability in female mice. **g**, Schematic of the novel object recognition test. **h, i**, No effect of chemogenetic activation (**h**, *N* = 6 mCherry and 6 hM3Dq female mice; two-way RM ANOVA, main effect of objects: *F*(1, 20) = 8.868, \*\**P* = 0.0074) or inhibition (**I**, *N* = 5 mCherry and 6 hM4Di female mice; two-way RM ANOVA, main effect of objects: *F*(1, 9) = 6.081, \**P* = 0.0358) of PL OXTR neurons on novel object recognition in female mice. Error bars indicate ±s.e.m. N, novel; C, cagemate; S, social; E, empty; NO, novel object; FO, familiar object; PL, prelimbic cortex; DCZ, deschloroclozapine. \**P* < 0.05, \*\**P* < 0.01, \*\*\**P* < 0.001 and \*\*\*\**P* < 0.0001. ^#^*P* < 0.05, ^##^*P* < 0.01 and ^###^*P* < 0.001 (two-sided one-sample *t*-tests against zero). Full statistical results are provided in **Supplementary Table 1**.

**Extended Data Fig. 5:**
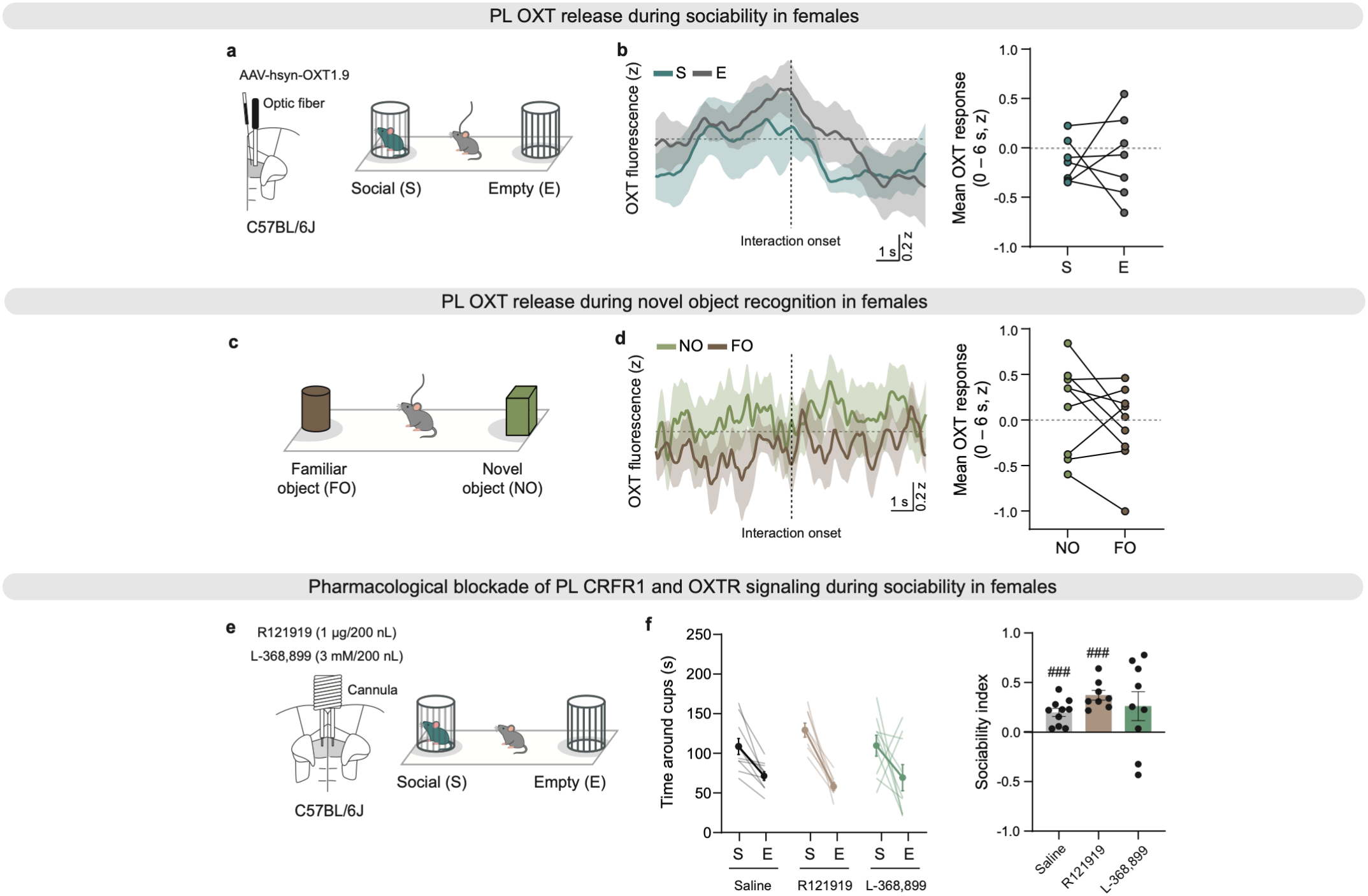
PL OXT release does not differentiate social from nonsocial stimuli or novel from familiar objects, and blockade of PL CRFR1 or OXTR signaling does not alter sociability in females. **a**, Viral strategy and optic fiber implantation for monitoring OXT release in the PL and schematic of the sociability test. **b**, PL OXT release did not differ between social and empty cup interactions in female mice (*N* = 7 female mice). **c**, Schematic of the novel object recognition test. **d**, PL OXT release did not differ between novel and familiar object interactions in female mice (*N* = 9 female mice). **e**, Schematic of the sociability test following intra-PL infusion of saline, R121919 or L-368,899. **f**, Pharmacological blockade of PL CRFR1 or OXTR signaling did not affect sociability in female mice (*N* = 10 saline, 8 R121919 and 9 L-368,899 female mice). Error bars and shaded areas indicate ±s.e.m. S, social; E, empty; NO, novel object; FO, familiar object; PL, prelimbic cortex; OXT, oxytocin. ^###^*P* < 0.001 (two-sided one-sample *t*-tests against zero). Full statistical results are provided in **Supplementary Table 1**.

**Extended Data Fig. 6:**
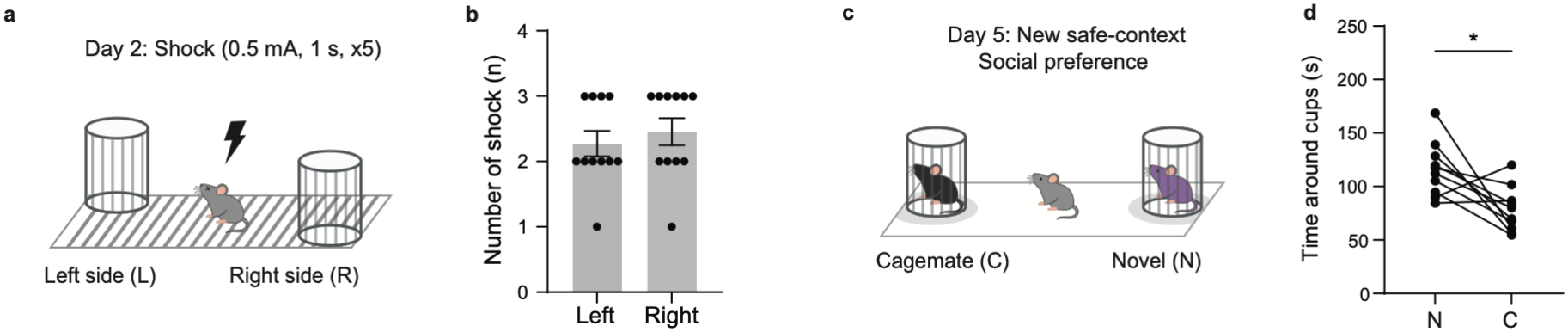
Social novelty preference is restored in a new safe context following threat exposure. **a**, Schematic of footshock exposure on Day 2, during which mice received five footshocks (0.5 mA, 1 s). **b**, The number of footshocks received on the left and right sides of the chamber did not differ (*N* = 11 female mice). **c**, Schematic of the social preference test in a new safe-context on Day 5. **d**, Mice exhibited a preference for novel mice over cagemates in the new safe context (*N* = 10 female mice, two-sided paired *t*-test, \**P* = 0.0147). Error bars indicate ±s.e.m. N, novel; C, cagemate; L, left; R, right. Full statistical results are provided in **Supplementary Table 1**.

**Extended Data Fig. 7:**
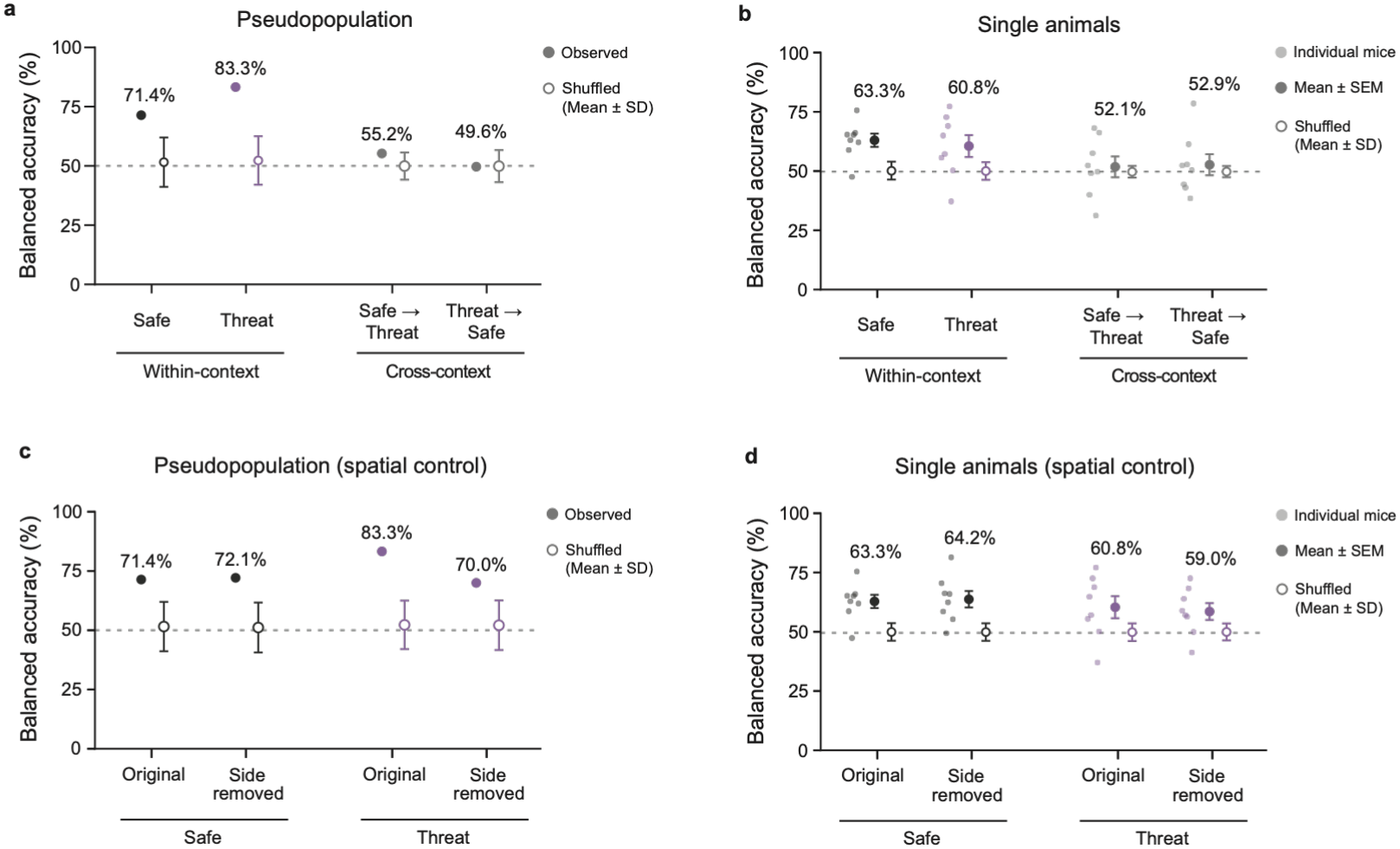
Decoding of novel and cagemate interactions from PL CRFR1 population activity within and across environmental conditions. **a**, Balanced accuracy of linear classifiers decoding novel versus cagemate interactions from a pseudopopulation of co-registered PL CRFR1 neurons across safe (Day 1) and threat (Day 3) (*n* = 96 neurons/*N* = 8 female mice). Classifiers were evaluated on held-out interaction bouts within each day (Safe: \**P* = 0.030, Threat: \*\**P* = 0.006) or trained on one day and tested on the other (Safe → Threat: *P* = 0.15, Threat → Safe: *P* = 0.55, one-sided permutation tests). Novel and cagemate cup sides were switched across days in 7 of 8 mice. **b**, Decoding accuracy for classifiers trained separately in each mouse (*N* = 8 mice, Safe: \*\**P* = 0.001, Threat: \*\**P* = 0.002, Safe → Threat : *P* = 0.20, Threat → Safe: *P* = 0.11, one-sided permutation tests on the across-mouse mean). **c,d**, Within-day decoding before (Original) and after projecting out neural activity encoding left versus right arena side outside interaction bouts (Side removed) in the pseudopopulation (**c**, Safe: \**P* = 0.024, Threat: \**P* = 0.044) and individual mice (**d**, *N* = 8 mice, Safe: \*\**P* = 0.001, Threat: \*\**P* = 0.008 with one-sided permutation tests). Black circles indicate observed accuracy (**a, c**) or mean ± s.e.m. across mice (**b, d**), blue circles indicate individual mice, open circles and error bars indicate mean ± s.d. across 1,000 intact-bout label permutations, and dotted lines indicate chance (50%).

**Extended Data Fig. 8:**
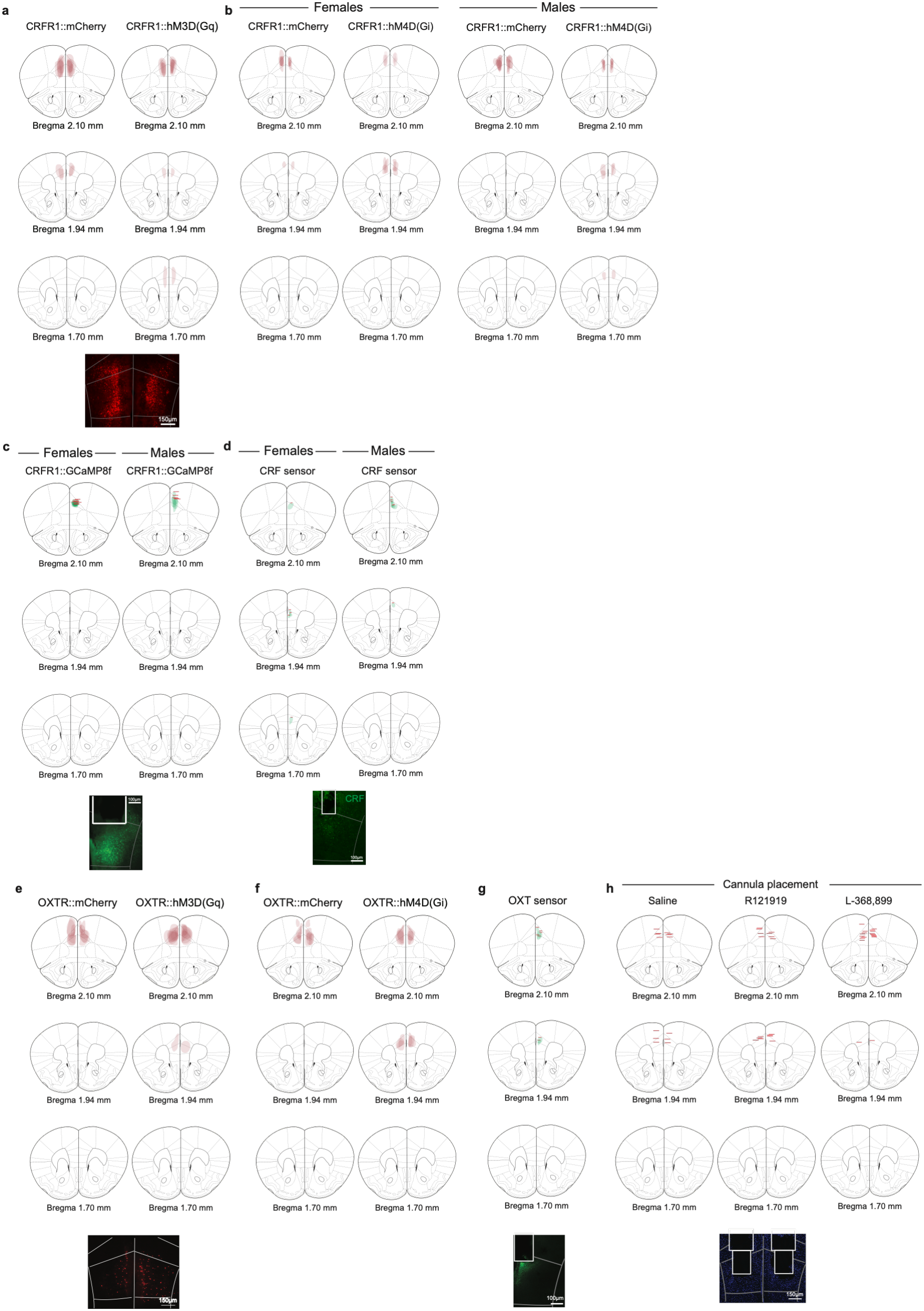
Histological verification of viral expression and implant placements in the PL. **a**, Distribution of viral expression in the PL of mCherry control and hM3D(Gq) female mice. **b**, Distribution of viral expression in the PL of mCherry control and hM4D(Gi) female and male mice. **c**, GRIN lens placements for calcium imaging of PL CRFR1 neurons in female and male mice. **d**, Optic fiber placements for monitoring CRF release in the PL of female and male mice. **e, f**, Distribution of viral expression in the PL of mCherry control and hM3D(Gq) (**e**) or hM4D(Gi) (**f**) female mice, respectively. **g**, Optic fiber placements for monitoring OXT release in the PL of female mice. **h**, Cannula placements for intra-PL infusion of saline, R121919 or L-368,899. Numbers indicate anterior–posterior coordinates relative to bregma. Scale bars, 150 μm (**a**) and 100 μm (**c,d**). PL, prelimbic cortex; GRIN, gradient-index; CRF, corticotropin-releasing factor; OXT, oxytocin.

**Extended Data Table 1:** Electrophysiological properties of PL CRFR1 neurons before and after OXTR activation. Data are presented as mean ± s.e.m. (*n* = 9 neurons from 4 female mice; two-sided paired t-test, \**P* = 0.0353).

| **Parameter** | **Baseline** | **TGOT (1μM)** |
|---|---|---|
| Resting membrane potential (mV) | -78.7 ± 1.4 | -81.4 ± 2.0* |
| Capacitance (pF) | 137.2 ± 12.4 | - |
| Input resistance (MΩ) | 150.1 ± 6.8 | 158.7 ± 13.6 |
| Rheobase (pA) | 71.1 ± 9.5 | 111.1 ± 25.0 |

## Notes

### Competing Interest Statement

The authors have declared no competing interest.

